# Transient elasticity of TPX2 condensates reinforces microtubules against local buckling

**DOI:** 10.64898/2026.12.18.775353

**Authors:** Sanjay Kumar Keshava, J. Pedro de Souza, Jodi Kraus, Howard A. Stone, Sabine Petry, Joshua W. Shaevitz

## Abstract

Cytoskeletal structures such as the spindle must bear physical loads, even while reorganizing dynamically. Several proteins that make up the spindle are known to phase separate into biomolecular condensates—viscoelastic materials that can respond elastically to rapid deformation but flow over longer times. Among them, TPX2 forms a coating on microtubules that breaks up into droplets and organizes branching microtubule nucleation during spindle assembly. Although the liquid-like behavior of this coating is known to promote branching and bundling, whether the coating can mechanically stabilize microtubules under force remains unknown. Using atomic force microscopy, we show that TPX2 coatings reinforce microtubules under rapid local loading. Thin, lattice-bound coatings have little effect, whereas coatings thicker than the microtubule wall, though much softer, nearly double the force required for local shell buckling. Thick coatings respond elastically when loaded rapidly but relax stress over tens of seconds, well before breaking up into droplets. The observed reinforcement is consistent with a shell-mechanics scaling model using independently measured parameters. Our results suggest that, through their viscoelasticity, condensates can bear load without solidifying. This transient elasticity may help liquid-like assemblies mechanically stabilize cytoskeletal structures while allowing for reorganization on longer timescales.

## I. INTRODUCTION

A hallmark of biological structures is their ability to bear mechanical loads while simultaneously reorganizing. A striking example is the eukaryotic spindle, which provides a dynamic scaffold for chromosome segregation [1]. Built from microtubules, motors, and microtubule-associated proteins (MAPs), the spindle must bear and generate forces to move the genome, yet assemble, reorganize, and disassemble each time a cell divides [2–4]. Load bearing and reorganization need not conflict: a viscoelastic material can behave like a solid on short timescales and like a liquid on long ones [5]. Indeed, the spindle exhibits a viscoelastic response, attributed largely to the dynamic crosslinking of microtubules [2, 6]. At the filament scale, several spindle MAPs form biomolecular condensates that coat microtubules [7, 8]. Condensates are also viscoelastic [9, 10], with stress relaxation shaping processes such as fusion [11], yet their functions, from compartmentalization to capillary reorganization, are typically attributed to liquid-like properties [12–15]. Their solid-like character has been studied mainly as pathological aging [9, 16, 17] or regulated changes in material state [18, 19], leaving the mechanical role of their inherent short-time elasticity largely unexplored [20–22]. Could this transient elasticity allow a liquid-like condensate to reinforce the filament it coats?

Whether a coating can reinforce a filament depends on how the filament deforms. Microtubules are cylindrical shells that can bend and buckle as whole filaments [23, 24] or deform in cross-section [25]. Local compression flattens and buckles the shell [26, 27], and such flattening also accompanies bending [28]. The filament’s environment [24, 29, 30], including MAPs [31, 32], influences how microtubules deform. The usual explanation for how MAPs alter microtubule mechanics is that they modify interactions between tubulin dimers in the lattice [33– 35]. MAP condensates, however, can form thick, liquid-like coatings [36–38] that could themselves bear load as they deform with the microtubule wall. This would require the coating to respond elastically over the loading time [5], and its contribution would depend on its modulus, thickness and coupling to the wall. Because the local buckling resistance of a shell rises steeply with wall thickness, even a soft coating could, if thick enough, substantially reinforce it [39, 40].

During spindle assembly, many microtubules nucleate as branches from existing ones, a process that involves the MAP TPX2 forming a liquid-like condensate coating on microtubules [41, 42]. Through a Rayleigh–Plateau instability, the coating breaks up over minutes into regularly spaced droplets [36], from which new branches nucleate [36, 42]. This links slow capillary reorganization of the coating to branching [43], but leaves open how the same coating responds to rapid loading.

Here we use atomic force microscopy (AFM) to indent and locally buckle individual microtubules in vitro [26, 27]. Thin, lattice-bound TPX2 films have little effect on the buckling force, whereas the thickest coatings nearly double it despite being much softer than the microtubule wall. The coating relaxes stress over a timescale that lies between the rapid loading at which it reinforces and its slower breakup into droplets, which we image by total internal reflection fluorescence (TIRF) microscopy. A shell-theory scaling model [39, 40] with independently measured inputs is consistent with the size of the reinforcement. Our results suggest that, through transient elasticity, a liquid-like condensate can reinforce the structure it coats while retaining the fluidity to reorganize.

## II. RESULTS

### A. A TPX2 coating raises the microtubule buckling force

We first asked how a TPX2 coating changes the response of individual microtubules to local indentation. GMPCPP-stabilized microtubules adsorbed to mica were imaged and indented in buffer using AFM, either bare or after adding 650 nM TPX2 (Fig. 1a; Methods). In Fig. 1b,c, the bare microtubule has a uniform height of ∼25 nm as expected [26, 44], whereas the coated one is taller, with a mean height of ∼35 nm and local maxima reminiscent of breakup into droplets [36]. The coating is thus ∼10 nm thick here, although its thickness can vary considerably along and between microtubules. We indented microtubules at a single point at 0.5 *µ*m s^*−*1^ (loading time *<* 100 ms; Fig. 1d). The force *F* rises smoothly with indentation *δ* until a first abrupt change in slope, which defines the buckling point (*δ*_*c*_, *F*_*c*_) and is the signature of local shell buckling as the cross-section flattens under the tip [26, 27]. Buckling may involve the disruption of lattice bonds at the molecular scale. In the bare example, buckling occurs at *F*_*c*_ ≈ 0.5 nN and *δ*_*c*_ ≈ 8 nm (Fig. 1d, left), comparable to previous measurements [26, 27]. Because buckling marks a loss of mechanical stability [40], and indentation beyond it can damage microtubules (*SI Appendix*, Fig. S1) [26, 27], we use *F*_*c*_ as a measure of stability against local deformation. For this coated microtubule, buckling occurs at *F*_*c*_ ≈ 1.0 nN, about twice the bare value, and at a larger indentation, *δ*_*c*_ ≈ 22 nm (Fig. 1d, right). The initial slope is also shallower: the coated microtubule is more compliant at first, yet withstands a larger force before buckling. Does this reinforcement arise from lattice binding, as proposed for several MAPs [33–35], or from the coating acting as a material layer? To distinguish the two, we varied the TPX2 concentration to tune the coating from thin, lattice-bound layers to progressively thicker ones.

**FIG. 1.**
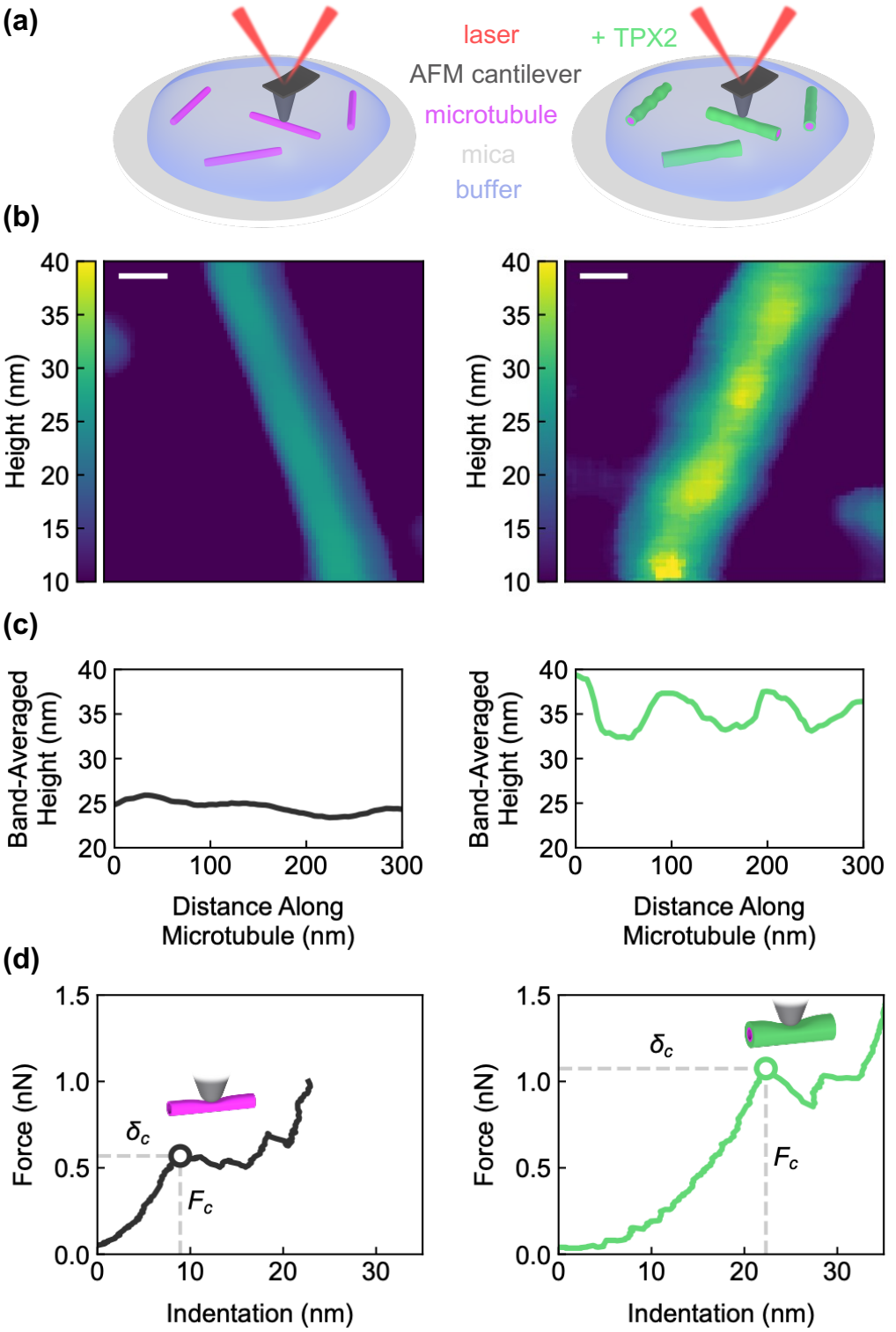
A TPX2 coating raises the force needed to locally buckle a microtubule. **(a)** Experimental setup (not to scale): GMPCPP-stabilized microtubules (magenta) adsorbed to mica (light gray) were imaged and indented using AFM (cantilever, dark gray; beam, red) in buffer (blue), either bare (left) or with TPX2 (green) at 650 nM (right). **(b)** Topographic AFM images of a bare (left) and a TPX2-coated (right) microtubule, on the same color scale. Widths are broadened by the finite tip size. Scale bars, 50 nm. **(c)** Height along each microtubule in (b), averaged over a band centered on its axis. **(d)** Representative force–indentation curves at 0.5 *µ*m s^*−*1^ (loading time *<* 100 ms) on a bare (left) and a TPX2-coated (right) microtubule. Open circles, buckling point (first abrupt slope change); dashed lines, *F*_*c*_ and *δ*_*c*_. Insets, indentation schematics. Images (b,c) and curves (d) are from different microtubules. Additional examples are shown in *SI Appendix*, Figs. S2 and S3. See Methods and *SI Appendix*.

### B. TPX2 coverage and heterogeneity increase with concentration

Before measuring the mechanics at different concentrations, we visualized how TPX2 associates with microtubules from 0 to 650 nM using TIRF microscopy (Fig. 2a; Methods). This range spans estimated TPX2 concentrations in cells (∼20–300 nM) [45–47], and includes estimates from cancer cells, which can be severalfold higher [48, 49]. TPX2 fluorescence increases with concentration, both on individual microtubules (Fig. 2b) and in the mean intensity pooled over many microtubules (Fig. 2c). TPX2 remains detectable down to 5 nM (*SI Appendix*, Fig. S4), an order of magnitude below its reported bulk saturation concentration (∼50– 200 nM) [14, 42], consistent with prewetting-like behavior [13, 37, 38].

**FIG. 2.**
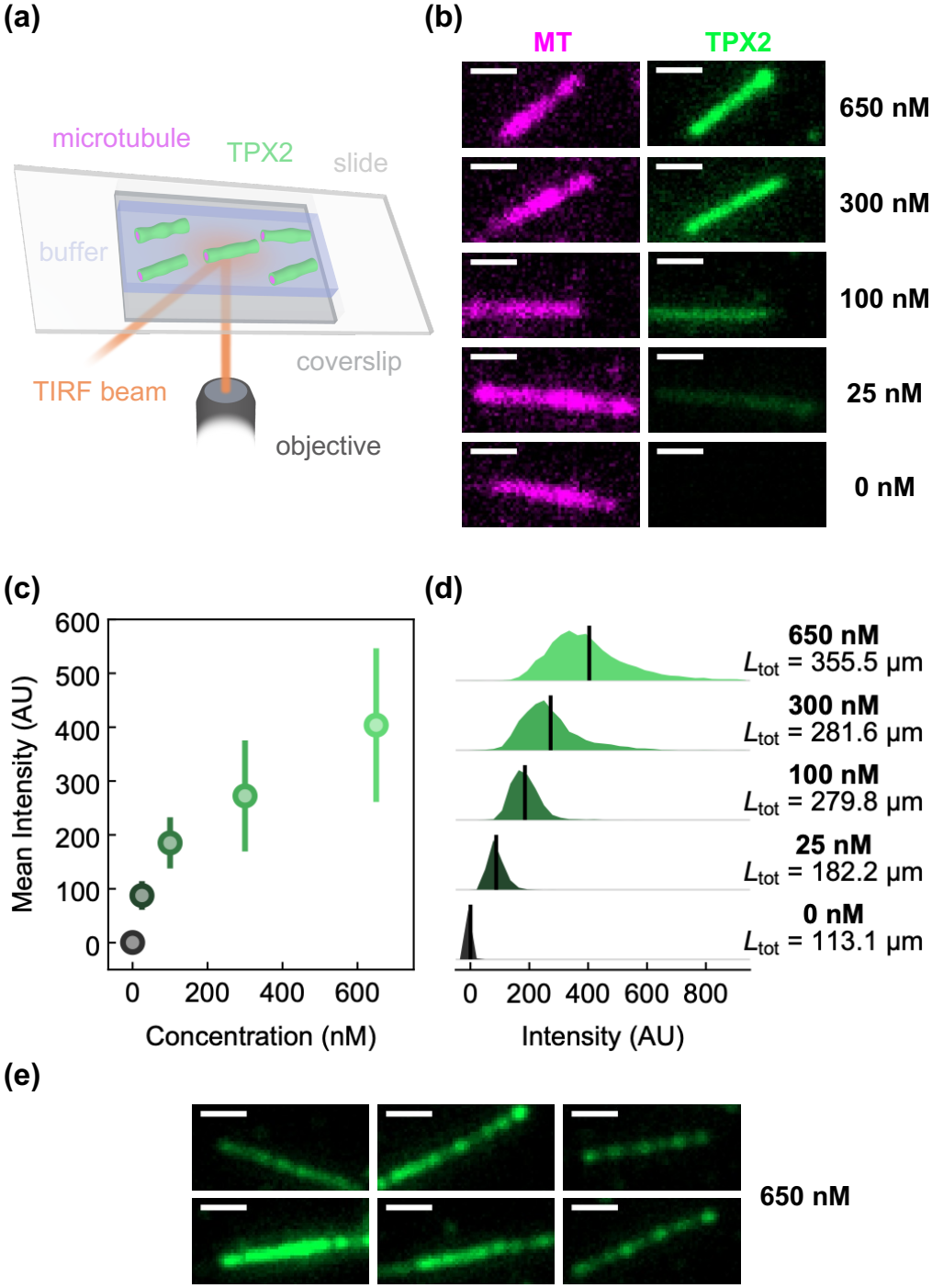
TPX2 binds microtubules at low concentrations and forms increasingly uneven coatings at high concentrations. **(a)** Experimental setup (not to scale): fluorescently labeled GMPCPP-stabilized microtubules (magenta) attached to a functionalized coverslip (gray) in buffer (blue), in a flow chamber assembled on a slide (light gray), were imaged by TIRF microscopy (beam, orange; objective, dark gray) after adding fluorescently labeled TPX2 (green). **(b)** TIRF images of individual microtubules (left) and TPX2 (right) at 0–650 nM TPX2, shown with the same contrast per channel. Scale bars, 1 *µ*m. **(c)** Mean TPX2 intensity along microtubules versus concentration, pooled over many microtubules; error bars, s.d. of the pooled intensities. **(d)** Distributions of the pooled intensities in (c); vertical lines, means; *L*_tot_, total microtubule length analyzed. **(e)** TPX2 on microtubules at 650 nM, imaged within 30 min of addition, ranging from fairly even films to patchy films to regularly spaced droplets. Scale bars, 1 *µ*m. Binding at 5 nM is shown in *SI Appendix*, Fig. S4. See Methods and *SI Appendix*.

With increasing concentration, the distribution of pooled intensities (Fig. 2d) broadens and develops a longer high-intensity tail, indicating increasingly heterogeneous coatings with local accumulations of TPX2. Consistent with this, coatings at 650 nM vary considerably in morphology (Fig. 2e), from fairly even films, to uneven films with bright and dim patches, to regularly spaced droplets consistent with the Rayleigh–Plateau breakup of a liquid-like film [36]. This variation partly reflects the time since TPX2 addition, as films break up into droplets over minutes [36].

### C. Reinforcement increases with coating thickness

We next measured the coating thickness at each TPX2 concentration from AFM height profiles pooled over many microtubules (Fig. 3b; Methods). The coatings fall into two regimes (Fig. 3a, right): at 25 and 100 nM, TPX2 forms films only ∼1–2 nm thick, consistent with lattice binding, whereas at 300 and 650 nM the mean thickness rises to ∼6 and ∼11 nm, thicker than the microtubule wall (up to ∼4 nm [27, 44]). As with the TIRF intensities (Fig. 2d), the height distributions broaden and develop long tails with concentration (*SI Appendix*, Fig. S5), so coatings can be locally much thicker than their mean [36], reaching tens of nanometers at 650 nM. To relate coating thickness to mechanics, we recorded many force–indentation curves at each concentration. From each curve, we extracted *F*_*c*_ and *δ*_*c*_ and plotted them against each other in Fig. 3a, with one point per curve; Fig. 3c,d shows their distributions (values in *SI Appendix*, Table S1). Bare microtubules form a tight cluster, with mean *F*_*c*_ ≈ 0.5 nN and *δ*_*c*_ ≈ 8 nm, and thin films at 25 and 100 nM leave both nearly unchanged. Thick coatings at 300 and 650 nM instead shift the cluster to larger *δ*_*c*_ and *F*_*c*_ and elongate it along a diagonal: the mean *F*_*c*_ rises to 0.75 and 1.01 nN and the mean *δ*_*c*_ to ∼15 and ∼22 nm. The correlation (Methods) between *F*_*c*_ and *δ*_*c*_ strengthens with coating thickness, from *ρ* = 0.33 for bare microtubules to *ρ* = 0.68 at 650 nM.

**FIG. 3.**
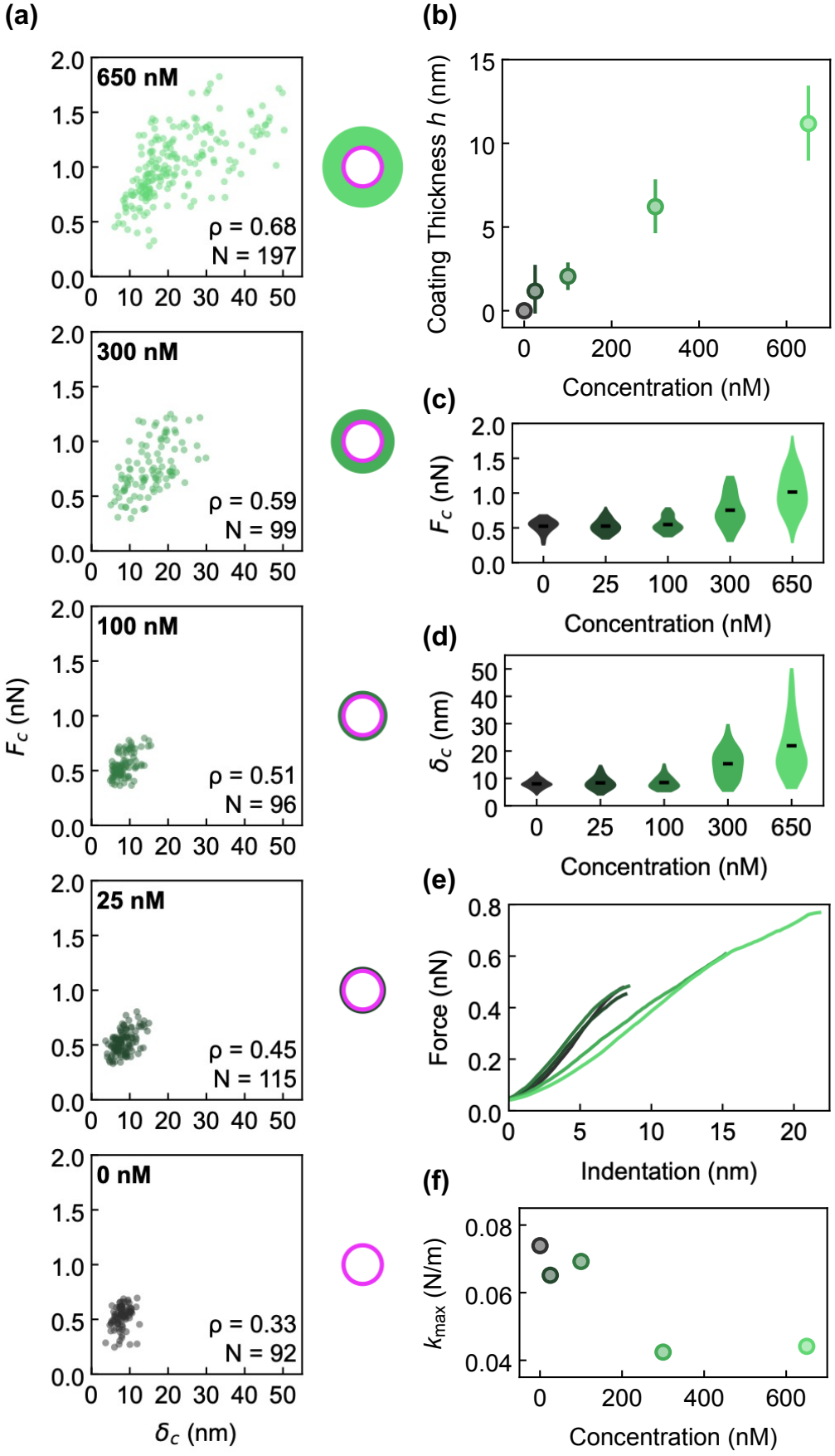
Thick TPX2 coatings reinforce microtubules, whereas thin films have little effect. **(a)** Buckling force *F*_*c*_ versus buckling indentation *δ*_*c*_ at 0–650 nM TPX2 (bottom to top). Each point is from one force–indentation curve at 0.5 *µ*m s^*−*1^ (loading time *<* 100 ms); *N*, number of curves; *ρ*, Spearman rank correlation coefficient. Right, cross-sections of the microtubule (magenta) and coating (green), drawn to scale using, from (b), the mean coating thickness. **(b)** Mean coating thickness *h* versus TPX2 concentration, from AFM height profiles relative to bare microtubules; error bars, bootstrapped 95% confidence intervals. Thicknesses are likely lower bounds because imaging compresses the coating. Height distributions are in *SI Appendix*, Fig. S5. **(c,d)** Distributions of *F*_*c*_ (c) and *δ*_*c*_ (d) for the points in (a); black bars, means. **(e)** Averaged force–indentation curves at each concentration, shown up to the mean *δ*_*c*_ (with error bars in *SI Appendix*, Fig. S6b). **(f)** Peak indentation stiffness *k*_max_ from each averaged curve in (e) versus TPX2 concentration (one value per concentration; *SI Appendix*, Fig. S6a). Colors indicate TPX2 concentration (dark gray, 0 nM; dark to light green, 25–650 nM). Summary statistics are in *SI Appendix*, Tables S1 and S2. See Methods and *SI Appendix*.

Lattice binding alone could reinforce microtubules. TPX2 is known to link adjacent tubulin dimers along and across protofilaments [34] and may thereby strengthen the lattice. Finite-element models have also predicted that MAPs binding in the grooves between protofilaments, where the wall is thinnest, could stiffen the shell under indentation [26, 27, 35]. The thin films studied here test both ideas. TPX2 binds microtubules at 25 and 100 nM: it is detected by TIRF at low concentrations (Fig. 2b; *SI Appendix*, Fig. S4), raises the mean microtubule height (Fig. 3b), and increases the AFM pull-off force (*SI Appendix*, Fig. S7b). Yet the buckling force and indentation (Fig. 3a,c,d) and the peak indentation stiffness (Fig. 3f) remain nearly unchanged. Previous work has shown that a ∼1 nm layer of bound tau likewise leaves the indentation stiffness unchanged [35]. For TPX2, any lattice strengthening has a minimal effect on indentation or buckling. TPX2 bound in the grooves is likely too soft to stiffen the shell. Lattice-bound TPX2 alone therefore provides little, if any, reinforcement.

By contrast, the thick coatings at 300 and 650 nM substantially reinforce microtubules (Fig. 3a,c), and three observations indicate that the coating itself bears load. First, a coating that the tip simply pushed aside would add indentation at little cost in force, shifting the points in Fig. 3a horizontally; instead, both *δ*_*c*_ and *F*_*c*_ increase, so the extra indentation carries load. Second, the coating is compressed: *δ*_*c*_ often exceeds the diameter of the microtubule lumen (∼17 nm [27, 44]), the most by which the shell alone could be indented, and the mean *δ*_*c*_ increases by about the mean coating thickness (*SI Appendix*, Tables S1 and S2). Third, the diagonal spread in Fig. 3a likely reflects variation in local coating thickness (*SI Appendix*, Fig. S5): a thicker coating that bears load should raise both *δ*_*c*_ and *F*_*c*_, and curves that indent further do buckle at higher forces. The distributions at 300 and 650 nM also overlap, as expected if both sample a continuum of local thicknesses, suggesting that concentration acts mainly through local coating thickness.

Thick coatings also make microtubules more compliant. Averaged force–indentation curves (Fig. 3e) overlap at 0–100 nM but rise less steeply at 300 and 650 nM, and their maximum slope, *k*_max_, drops from ∼0.07 N m^*−*1^ for bare microtubules and thin films to ∼0.04 N m^*−*1^ for thick coatings (Fig. 3f), consistent with a soft layer compressed in series with the stiffer shell. Coated microtubules are thus more compliant yet bear a larger load before buckling, a combination that strengthened lattice bonds alone would not produce, since they should stiffen the microtubule.

Control measurements argue against other sources of reinforcement. Adhesion and surface tension are too weak to account for it (*SI Appendix*, Fig. S7b; Methods). Aging is also unlikely: at 650 nM, *F*_*c*_ is already high within minutes of TPX2 addition, and no consistent trend appears across concentrations over ∼90 min (*SI Appendix*, Fig. S7a), whereas condensates typically age over several hours to days [9]. Together with the thin-film results, these observations indicate that thick coatings reinforce microtubules by bearing load as a material layer that deforms with the wall.

### D. Transient coating elasticity can explain the reinforcement

TPX2 coatings on microtubules show liquid-like behavior on longer timescales. In our TIRF assays, uniform coatings at 650 nM broke up into regularly spaced droplets within ∼7 min of TPX2 addition (Fig. 4c), consistent with previous work [36]. How can a liquid-like condensate bear load? A likely answer is viscoelasticity. We measured force relaxation on coated microtubules by indenting them with the AFM to a force below *F*_*c*_ and then holding the z-piezo position fixed (Methods). The force decayed over time, indicating viscoelastic behavior, whereas it remained nearly constant on mica and on bare microtubules, as expected for elastic materials (Fig. 4a).

**FIG. 4.**
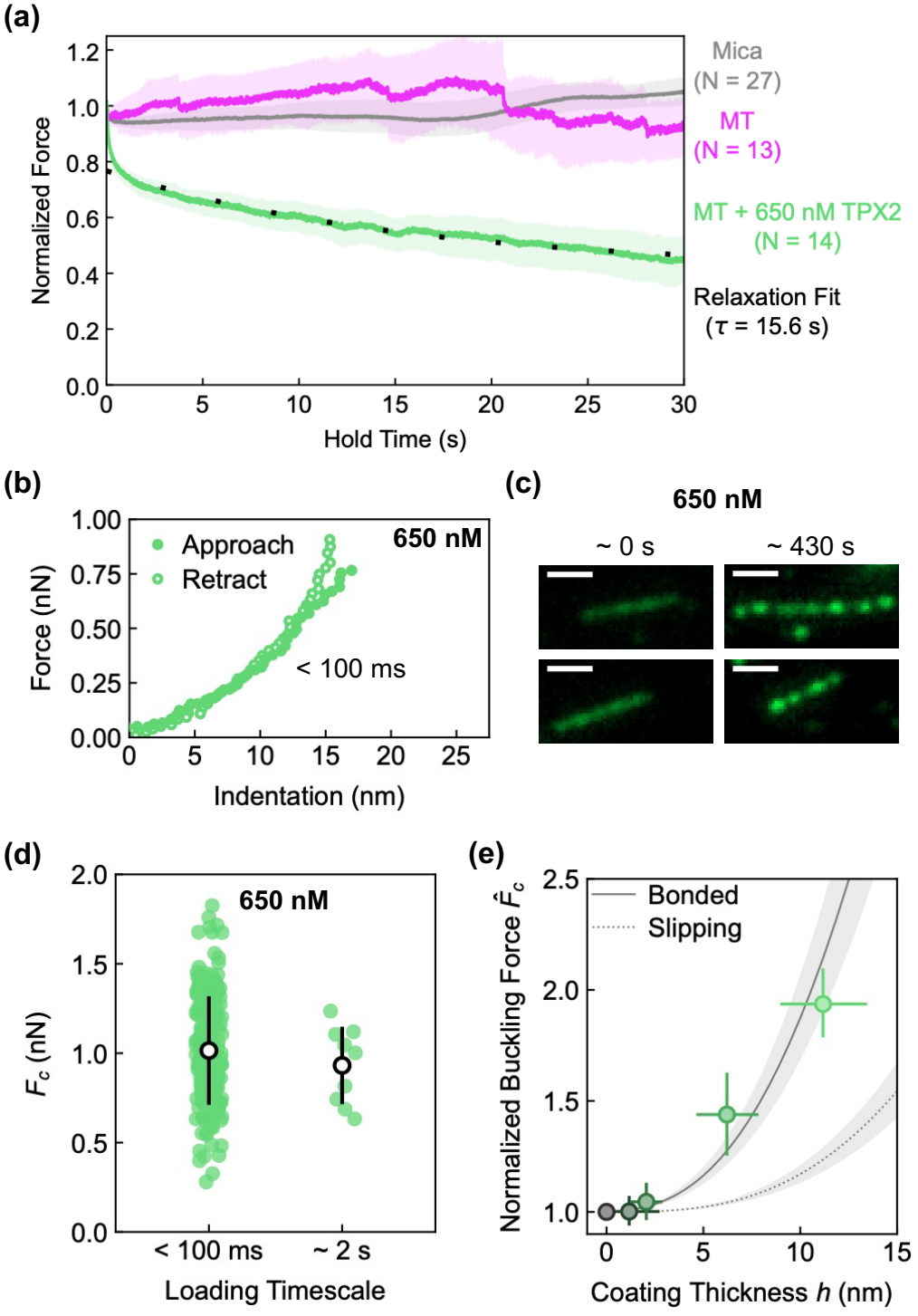
Transient elasticity of the coating can explain the reinforcement. **(a)** Force-relaxation curves, each normalized to its initial value and then averaged: the tip indents to a force below *F*_*c*_ and the z-piezo position is then held fixed. Mica, gray; bare microtubules, magenta; TPX2-coated microtubules, green; shading, bootstrapped 95% confidence interval. Black squares, offset single-mode Maxwell fit to the coated data (apparent relaxation time *τ* = 15.6 s, 95% CI 7.2–47.1 s; *SI Appendix*, Fig. S8a). **(b)** Approach (filled) and retract (open) curves on a coated microtubule at 0.5 *µ*m s^*−*1^, below *F*_*c*_ (more examples in *SI Appendix*, Fig. S8b). **(c)** TIRF images of TPX2 on microtubules ∼0 s and ∼430 s after adding 650 nM TPX2 (different microtubules, same sample): uniform coatings break up into droplets. Scale bars, 1 *µ*m. **(d)** Buckling forces of microtubules coated at 650 nM TPX2, at 0.5 *µ*m s^*−*1^ (loading time *<* 100 ms; *N* = 197) and 0.01 *µ*m s^*−*1^ (∼2 s; *N* = 9). Loading time, mean *δ*_*c*_ divided by approach speed. Points, individual curves; open circles and bars, mean ± s.d. **(e)** Normalized buckling force 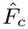 (mean *F*_*c*_ at each concentration divided by that of bare microtubules) versus mean coating thickness *h* (dark gray, 0 nM, where 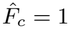 and *h* = 0 by definition; dark to light green, 25–650 nM). Error bars, bootstrapped 95% confidence intervals. Lines, shell-model predictions for a coating bonded to the wall (solid) or slipping over it (dotted), using the measured wall and coating moduli (*SI Appendix*, Table S3); bands, 95% confidence intervals from the statistical uncertainty of the moduli alone. Values are in *SI Appendix*, Table S4; predictions for alternative parameters and fitting choices are in Table S5. See Methods and *SI Appendix*.

The relaxation therefore occurs in the coating, and an offset single-mode Maxwell fit [9] gives an apparent relaxation time *τ* ≈ 15 s (*SI Appendix*, Fig. S8a).

Since buckling measurements load the coating in less than 100 ms, much faster than the relaxation time *τ*, the coating should respond elastically. Consistent with this, approach and retract curves on coated microtubules below *F*_*c*_ nearly overlap, with little hysteresis (Fig. 4b; *SI Appendix*, Fig. S8b). We also buckled coated microtubules 50-fold more slowly (0.01 *µ*m s^*−*1^; loading time ∼2 s). Although drift limited the number of measurements (Methods), the mean buckling force at 650 nM remained high (∼0.93 nN, compared with ∼1.01 nN at 0.5 *µ*m s^*−*1^; Fig. 4d), well above that of bare microtubules (∼0.5 nN), which previous work found to be independent of approach speed [27]. Reinforcement thus persists up to loading times of ∼2 s, still shorter than *τ* and closer to the timescales of deformation in cells.

To quantify the short-time elasticity of the coating, we fit the initial part of the averaged force–indentation curve at 650 nM (Fig. 3e) with a Hertz model, giving an effective Young’s modulus *E*_TPX2_ ≈ 0.8 MPa (Methods). This is well above the moduli reported for bulk condensates (∼Pa to tens of kPa [9, 50]), but consistent with the coatings being imaged by AFM, here and previously [36], without the tip pushing through, which requires at least a few tenths of a megapascal (*SI Appendix*, section S2.11). The difference may reflect confinement of the coating to a surface-bound film only nanometers thick, anchored to the microtubule (Discussion).

The relaxation time (∼15 s) lies between the loading times at which reinforcement is observed (up to ∼2 s) and the time for droplet breakup (∼7 min). Together, the modulus and surface tension of the coating explain why breakup must be slower than relaxation. The Rayleigh–Plateau instability is driven by surface tension, which redistributes the condensate along the microtubule to reduce its surface area [36], with a stress of order *γ/r*_out_ ≈ 7 kPa, where *γ* ≈ 0.17 mN m^*−*1^ is the surface tension estimated from the pull-off force (Methods; *SI Appendix*, Fig. S7b) and *r*_out_ ≈ 24 nm is the outer radius of the coated microtubule. On timescales shorter than *τ*, however, the coating behaves elastically, with an effective shear modulus *G* = *E*_TPX2_*/*3 ≈ 0.26 MPa, about 40-fold larger, so surface tension can deform it only slightly. Beading can therefore proceed only once elastic stresses have relaxed and the coating can rearrange by viscous flow along the microtubule, just as shear relaxation limits the capillary-driven fusion of condensate droplets [11]. Reinforcement thus relies on the transient elasticity of a coating that is liquid-like over long times.

To understand the size of the reinforcement, we modeled the microtubule as a thin elastic shell (Methods). The wall resists a local load through its bending stiffness *D* and stretching stiffness *Y*. To estimate the buckling force, we combined the length of the dent formed under a point load [26] with the pressure at which a cylindrical shell buckles [39]. This gives the scaling estimate *F*_*c*_ ∼ *D*^3*/*4^*Y* ^1*/*4^*/R*^1*/*2^, where *R* is the radius of the wall’s mid-surface, the neutral surface about which the bare wall bends.

A coating of thickness *h* and effective modulus *E*_TPX2_ changes both stiffnesses, which we compute using laminate theory [51]. Because the coating is much softer than the wall (*E*_TPX2_ ≈ 0.8 MPa versus *E*_MT_ ≈ 260 MPa), it leaves *Y* and the position of the neutral surface nearly unchanged but, if thick enough, can substantially raise the bending stiffness, to *D*_eff_. The normalized buckling force 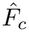 (coated divided by bare) therefore depends almost entirely on bending: 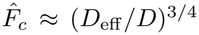, in which the unknown prefactor cancels. Because the coupling between coating and wall is unknown, we consider two limits: a bonded coating, which bends with the wall as one plate, and a slipping coating, which bends about its own center. Thickness matters more than stiffness, because bending weights material by the square of its distance from the neutral surface; a bonded coating lies far from it, like the flanges of an I-beam. A bonded TPX2 coating ∼300 times softer but ∼4.5 times thicker than the wall’s effective thickness (∼11 nm versus 2.5 nm; Methods) nearly triples *D* and roughly doubles the predicted buckling force. Because the same soft layer is compressed in series with the wall, coated microtubules are more compliant yet bear a larger load before buckling (Fig. 3e,f). With both moduli and the coating thickness measured independently of the buckling forces, the model predicts an increase in buckling force similar to what we observe (Fig. 4e)—at most ∼2% for thin films, and 1.04–1.28-fold (slipping–bonded) at ∼6 nm (measured, 1.44) and 1.24–2.14-fold at ∼11 nm (measured, 1.94). For thick coatings, the measured values lie well above the slipping prediction and near the bonded one. How close depends on the coating modulus and thickness, which are difficult to measure precisely for a soft, heterogeneous coating, and on the simplifications of the model, which shift its predictions in opposite directions (*SI Appendix*, section S2.14). The predictions therefore indicate the magnitude and trend of the reinforcement rather than its exact value. Across all alternative estimates we tested, however, the measured reinforcement for thick coatings exceeds the slipping limit, consistent with a coating coupled to the wall. Thus, the transient elasticity of a TPX2 coating can substantially raise microtubule resistance to local buckling by stiffening the wall in bending.

## III. DISCUSSION

A condensate coating fluid enough to break up into droplets over minutes, and a few hundred times softer than the microtubule wall, nearly doubles the force the wall can withstand before buckling. Solid-like behavior of condensates has mainly been linked to aging or to cell-regulated changes in material state [9, 16–19]. Here, by contrast, the coating is solid-like because it is loaded faster than it relaxes (∼15 s). Its solidity is a matter of timescale rather than material state.

The reinforcement we observe is against buckling of the microtubule’s cross-section as it flattens under local indentation. Such flattening can also accompany the bending and compression that microtubules routinely undergo in cells [24]. Microtubules flatten under osmotic pressure [25] and, when bent beyond a critical curvature, soften and kink like a drinking straw [28]. Strong and repeated bending damages them [52, 53], as does indentation beyond buckling (*SI Appendix*, Fig. S1) [26, 27]. A coating that reinforces against local buckling may therefore limit such damage in cells, a possibility that bending measurements on coated microtubules could test.

The reinforcement relies on a short-time modulus (∼0.8 MPa) far above those of bulk condensates [9, 10, 50], which are usually measured as free, micron-sized droplets. Two differences may explain this: the coating is a film only nanometers thick, and it is anchored at many points, because TPX2 binds the microtubule lattice [34]. Such confinement can slow molecular rearrangements [37, 54], both stiffening the material and delaying its relaxation, consistent with a relaxation time at the slow end of reported values [9, 10]. Condensates of other MAPs that form on microtubules [37, 55] may share these properties, so MAPs could alter microtubule mechanics as coatings, not only by binding the lattice. Because the tubulin code patterns where MAPs bind [56], and condensate properties depend on salt, pH and phosphorylation [18, 50, 57, 58], cells could control the location, strength and timescale of this reinforcement.

Across their short axis, spindles respond elastically over seconds and viscously over tens of seconds [6]. The viscous relaxation has been attributed to dynamic crosslinking between microtubules [6]; TPX2 coatings relax over a similar time and could contribute to spindle viscoelasticity alongside crosslinkers. Over the minutes of spindle assembly and chromosome segregation, a coating would flow, accommodating internal rearrangements and breaking up into droplets that organize branching nucleation [36]. Collective motor activity, by contrast, generates rapidly fluctuating stresses that can bend and compress microtubules within about a second [59]. Against such loads, a coating would respond elastically and, by reinforcing individual microtubules, could help the spindle bear load. Reinforcement may also matter at branch sites, where TPX2 droplets concentrate [36, 42] and a daughter microtubule could laterally load the wall of its mother. Because TPX2 is overexpressed in many cancers, in which spindles are often abnormal [48, 49], altered coating mechanics, and with them spindle rheology, could contribute to these defects.

Condensate viscoelasticity has been widely measured [9, 10, 50], but the biological function of its short-time elasticity is less clear. Our results with TPX2 suggest one possible role: stabilizing the structure a condensate coats. Other surface-associated condensates may do the same, from tau envelopes that protect axonal microtubules [54, 55] to stress granules that plug damaged endolysosomal membranes [60]. The transient elasticity of condensates may itself be functional, so a condensate need not solidify to bear load. By separating timescales, a single material could stabilize a cellular structure like the spindle while still allowing it to reorganize, a strategy that cells may use and bio-inspired smart materials could adopt [61].

## IV. METHODS

### A. Protein Preparation

#### TPX2 purification

TPX2 was purified as described previously [42]; GFP-labeled TPX2 was used in all experiments. Briefly, *Xenopus laevis* TPX2 was cloned as an N-terminally tagged Strep-6×His-GFP-TEV-TPX2 fusion and transformed into Rosetta2 *E. coli* cells. Cells were grown at 37 ^*°*^C in LB medium to an OD of 0.5– 0.7, then cooled to 27 ^*°*^C and induced with 0.75 mM IPTG for a further 7 h. Cells were lysed with an EmulsiFlex (Avestin) in lysis buffer (50 mM Tris-HCl, pH 7.75, 15 mM imidazole, 750 mM NaCl) containing 2 mM PMSF, 6 mM BME, cOmplete EDTA-free protease inhibitor tablet (Sigma, 5056489001) and 10 *µ*g ml^*−*1^ DNase I from bovine pancreas. The lysate was clarified by ultracentrifugation at 105,000 × *g* and 4 ^*°*^C for 35 min, then bound to pre-washed Ni-NTA agarose beads (Qiagen, 1018236) in a gravity column, and the beads were washed with 10 column volumes of lysis buffer. The protein was eluted in lysis buffer containing 200 mM imidazole and further purified by gel filtration (Superdex 200 HiLoad 16/600, GE Healthcare, 28-9893-35) in CSF-XB buffer (10 mM HEPES, pH 7.75, 0.5 M KCl, 2 mM MgCl_2_, 1 mM CaCl_2_, 4 mM EGTA, 10% w/v sucrose). Peak fractions were pooled, concentrated (Amicon Ultra, ThermoFisher, 30,000 Da MWCO), flash-frozen and stored at −80 ^*°*^C. Protein concentrations were determined by SDS-PAGE and then Coomassie staining of a concentration series of the protein of interest alongside a BSA standard, or using Bradford dye (Bio-Rad).

#### Tubulin labeling

Bovine brain tubulin (PurSolutions) was labeled with a biotin tag or an Atto647 fluorophore using standard methods described previously [62, 63].

### C. AFM Data Collection

#### Sample preparation

Microtubules were polymerized from 20 *µ*M unlabeled bovine brain tubulin (PurSolutions) and 1 mM GMPCPP (Jena Bioscience) in BRB80 (40 *µ*l reaction, 1 h, 37 ^*°*^C), pelleted (13,300 rpm, 15 min) and resuspended in 40 *µ*l of BRB80. Freshly cleaved mica discs (Ted Pella) stuck on metal bases (Ted Pella) were incubated with 100 *µ*l of 1 M MgCl_2_ for 10 min and dried with nitrogen. Microtubules diluted 1:20 in BRB80 (60 *µ*l) were bound electrostatically for 10 min, washed with 5 × 100 *µ*l of BRB80 and covered with ∼100 *µ*l of BRB80, to which 30 *µ*l of BRB80 or TPX2 (freshly diluted in BRB80) was added and gently mixed; TPX2 concentrations are final concentrations in the resulting ∼130 *µ*l. Measurements were made in liquid at room temperature within ∼90 min of TPX2 addition. **Instrument**. We used a Bruker/JPK NanoWizard IV BioAFM with MLCT-Bio-DC-A cantilevers (nominal tip radius 20 nm and spring constant 0.07 N m^*−*1^), each calibrated by the contact-based method. Each sample used a new cantilever, replaced whenever imaging showed artifacts or broadened features, to avoid tip contamination and blunting.

#### Indentation

Microtubules were located in quantitative imaging (QI) mode, which records a force curve at each pixel (0.5 × 0.5 *µ*m, 128 × 128 pixels; setpoint 50– 200 pN, kept as low as stable imaging allowed; Z length 100 nm; Z speed 40 *µ*m s^*−*1^; 6.25 ms per pixel; 5 points in Z per nm). These scans, taken before and after indentation to check for drift, also provide the example images. Single-point force curves (Z length 100 nm; 5 points in Z per nm) were recorded at 0.5 or 0.01 *µ*m s^*−*1^, up to ∼2 nN to buckle microtubules or up to ∼1 nN to test elasticity without buckling. Slow curves were fewer (*N* = 9, at 650 nM) because nanoscale drift moved microtubules from under the tip. Indentation points were on different microtubules or at least ∼100 nm apart, about four dent lengths (*ℓ* ≈ 24 nm). Curves on nearby mica checked the tip and the deflection subtraction.

#### Topography

All height and coating-thickness data come from separate images, recorded with the same settings over 4 × 4 *µ*m (128 × 128 pixels), which improves background estimation and tilt removal and includes more microtubule length. Because the applied force varies between pixels and images, heights were read at a contact threshold of 75 pN above the baseline of each pixel’s force curve (AFM Data Analysis).

#### Force relaxation

Relaxation on mica and on bare and coated (650 nM TPX2) microtubules was recorded at 2,000 Hz (∼4 points per nm during approach and retraction) with a custom ramp: a 1 s hold 250 nm above the surface to let noise settle; approach at 0.5 *µ*m s^*−*1^ to 0.4 nN (bare microtubules) or 0.8 nN (coated microtubules and mica); a 30 s hold at constant Z; retraction (250 nm, 0.5 *µ*m s^*−*1^); and a final 1 s hold. Microtubule curves that buckled during loading were discarded.

### C. AFM Data Analysis

All data were analyzed with custom Python scripts.

#### Force–indentation curves and buckling

Approach and retract forces were baseline-corrected separately, using the mean force over the first 20 nm of the approach and the last 20 nm of the retract (non-contact regions). Contact was defined as the first of five consecutive approach points (1 nm) more than 25 pN above baseline (50 pN on mica). Indentation was computed as the piezo displacement from contact minus the cantilever deflection; retract curves were referenced to the same contact. Forces in contact were smoothed with a second-order Savitzky–Golay filter (2 nm window), with indentation computed from the unsmoothed force. The buckling point, the first abrupt change in slope, was chosen manually on the smoothed approach curve, giving *F*_*c*_ and *δ*_*c*_. Buckling measurements with strong baseline drift, positional drift, or no visible buckling were excluded. Elasticity-test curves were processed in the same way. The Spearman rank correlation between *F*_*c*_ and *δ*_*c*_ was computed over all curves at each concentration. Loading times are approximately the mean *δ*_*c*_ divided by the approach speed.

#### Averaged curves and stiffness

For each concentration, smoothed approach curves were interpolated linearly onto a common 0.2 nm grid from zero indentation (the acquisition spacing; no extrapolation) and averaged with equal weight over the curves contributing at each point, including data beyond buckling. The averages were then truncated at the mean *δ*_*c*_. The peak stiffness *k*_max_ is the largest slope of an unweighted cubic smoothing spline (SciPy UnivariateSpline; smoothing factor *s* = 0.005 nN^2^) fitted to each averaged curve, with d*F/*d*δ* evaluated at 500 equally spaced points. Fits to the averaged bare and 650 nM curves, for the wall stiffness and effective coating modulus, are described under Modeling.

#### Adhesion and surface tension

Retract curves were plotted against z-piezo position relative to contact (baseline-corrected, without deflection correction) and averaged as above. The pull-off force, the minimum of the averaged retract curve, stays below ∼50 pN, an order of magnitude below the ∼0.5 nN rise in *F*_*c*_ at 650 nM, so adhesion cannot explain the reinforcement. Treating the largest pull-off force (∼42 pN, 650 nM) as the capillary force on a fully wetted tip, *F* ≈ 4*πγR*_tip_, gives *γ* ≈ 0.17 mN m^*−*1^, consistent with previous work [14]. With the outer radius of the coated microtubule, *r*_out_ ≈ 24 nm (12.5 nm plus the mean coating thickness of 11.2 nm), the capillary pressure is *γ/r*_out_ ≈ 7 kPa.

#### Topography

Topography was reconstructed from the approach curve at each pixel of the raw QI data: the curve was smoothed (10 nm moving average), its baseline set to the median force over the first 20 nm, and the height taken where the force first exceeded the baseline by 75 pN and stayed above it for at least 1 nm. Images were then mean-plane-subtracted, median-filtered (50 nm, NaN-aware), interpolated over isolated missing pixels and cropped around microtubules. Height profiles were taken along manually constructed lines on the microtubule crest, averaged across a 20 nm-wide band (usually narrower than a pixel, so about two interpolated positions), and the mean of two nearby lines over flat background (free of microtubules, debris and aggregates) was subtracted. Profile points were pooled over microtubules. The mean height at each concentration is the mean of all pooled points, so longer microtubules contribute more, and the coating thickness *h* is the mean height minus that of bare microtubules. The mean height of bare microtubules, 24.1 nm, is slightly below their 25 nm diameter, consistent with slight compression at the 75 pN threshold. Example images and profiles were processed in the same way, but with a 55 pN threshold and a ∼40 nm median filter applied before cropping. Their height profiles were likewise averaged across a 20 nm-wide band, and the mean of two nearby background lines was subtracted from both the profile and the displayed image; heights quoted for these examples are means along the profile.

#### Force relaxation

Forces were baseline-corrected using the mean force over the first 40% of the approach. With *t* = 0 at the start of the hold, each trace was normalized by its initial force (mean of the first 25 points, 12.5 ms), so that each curve contributes its fractional relaxation. Normalized traces were interpolated linearly onto a common time grid (∼1 ms spacing; no extrapolation) and averaged at each time over the curves with data there. We averaged *N* = 27 curves on mica, *N* = 13 on bare microtubules and *N* = 14 on coated microtubules. The averaged curve for coated microtubules was fit over the full hold to a single-mode Maxwell model with an offset, *F* (*t*) = *F*_*∞*_ + *Ae*^*−t/τ*^, by unweighted nonlinear least squares, with plateau *F*_*∞*_, amplitude *A* and apparent relaxation time *τ >* 0 free. The fit gives, with bootstrapped 95% CIs, *F*_*∞*_ = 0.41 (0.06–0.54), *A* = 0.35 (0.25–0.70) and *τ* = 15.6 s (7.2–47.1 s). The offset is the part of the load that does not relax over the hold, including that borne by the elastic microtubule beneath the coating. We call *τ* apparent because it describes the force decay in this specific geometry, a tip indenting a coating on a microtubule, rather than a unique material constant of the coating. The averaged coated curve also shows a fast initial drop within ∼0.5 s (smaller on mica and bare microtubules), which the fit does not capture and which may reflect instrumental settling and faster relaxation modes. After this drop, ln(*F* − *F*_*∞*_) falls approximately linearly over most of the hold (*SI Appendix*, Fig. S8a), consistent with one dominant timescale. Relaxation may also continue beyond the hold, which drift limits to 30 s; because the hold spans only about two relaxation times, the upper end of the interval on *τ* is weakly constrained.

#### Statistics

*F*_*c*_ and *δ*_*c*_ are given as mean ± s.d. over all curves at each concentration, pooled across microtubules. The 95% confidence intervals were obtained by a microtubule-cluster bootstrap. At each concentration, we drew as many microtubules as were measured, uniformly at random with replacement, and kept all data from each drawn microtubule. We then recomputed the quantity of interest. Repeating this 1,000 times for force data and 10,000 times for heights gave a distribution, whose 2.5th and 97.5th percentiles define the interval. This gives the intervals of the mean *F*_*c*_ and *δ*_*c*_, the mean heights, the averaged force–indentation and force-relaxation curves at each indentation or time, and the fitted wall stiffness, coating modulus and relaxation parameters. Each relaxation curve came from a different microtubule. Some quantities combine coated and bare microtubules: the normalized buckling force, the coating thickness *h* and the modulus ratio *m*. For these, coated and bare microtubules were resampled independently. Each coated resample was then paired with one bare resample to compute the quantity, and the interval was taken from the resulting distribution in the same way.

### D. TIRF Data Collection

#### Sample preparation

Microtubules were polymerized from 20 *µ*M bovine brain tubulin (80% unlabeled from PurSolutions, 10% biotinylated, 10% Atto647-labeled) and 1 mM GMPCPP in BRB80 (40 *µ*l reaction, 45 min, 37 ^*°*^C), pelleted (13,300 rpm, 15 min), resuspended in 40 *µ*l of BRB80 and diluted ∼1:500 for imaging. Flow channels were assembled from PLL-PEG-biotin-functionalized coverslips, prepared as previously described [64, 65], and glass slides separated by double-sided tape. Each channel received 20 *µ*l of *κ*-casein (50 *µ*g ml^*−*1^) for 1 min, then 20 *µ*l of NeutrAvidin (50 *µ*g ml^*−*1^) for 5 min. Diluted microtubules were introduced and incubated for 5 min, the channel was washed with 20 *µ*l of BRB80, and GFP-TPX2, freshly diluted in BRB80 to the final concentration given, was introduced before imaging.

#### Instrument and imaging

Samples were imaged on a Nikon Ti2 RING TIRF microscope with an Apo TIRF 100× Oil DIC N2 objective and a Fusion BT camera, as 16-bit, 1024 × 1024-pixel frames (pixel size 0.065 *µ*m) acquired unbinned in fast scan mode. Laser power was kept low to limit bleaching: 5% for the 640 nm channel (microtubules) and 2% for the 488 nm channel (TPX2), both at 200 ms exposure. These settings were held constant throughout, and the RING TIRF was aligned to give even illumination, so that intensities could be compared between images. Each sample was imaged for no longer than 30 min after TPX2 addition, and times after addition were taken from the image metadata.

### E. TIRF Data Analysis

#### Intensity profiles

Images were analyzed with custom Python scripts. Microtubules were located in the 640 nm channel and cropped individually. TPX2 intensity profiles were then taken in the 488 nm channel along each microtubule and along a nearby line over background visually free of debris and aggregates, averaged across a band 6 pixels (0.39 *µ*m) wide. For each microtubule, the mean of all finite points in its background profile was subtracted from its intensity profile. Profile points were pooled over microtubules, so longer microtubules contribute more points, giving the mean TPX2 intensity and its standard deviation at each concentration, the distributions of pooled intensities, and the total microtubule length analyzed.

#### Image display

The profiles used for analysis were neither clipped nor rescaled, and retain negative values (due to background subtraction). The displayed images are background-subtracted: the background mean was subtracted from every pixel and negative values were set to zero. They were then scaled linearly between fixed limits and clipped outside them, with the same limits across each set of images compared.

### F. Modeling Indentation and Buckling of TPX2-Coated Microtubules

We summarize the scaling model here. Full derivations, parameter choices, sensitivity tests and assumptions are provided in *SI Appendix*, section S2.

#### Bare shell

We model the microtubule (outer radius 12.5 nm) as a thin, homogeneous, isotropic elastic cylindrical shell with effective wall thickness *t* = 2.5 nm and radius *R* = 11.25 nm [26, 27] (*SI Appendix*, Fig. S9). *R* is measured to the mid-surface of the wall, the neutral surface about which the bare wall bends. The wall has plate modulus 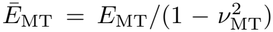, where *E*_MT_ is its Young’s modulus and *ν*_MT_ its Poisson ratio. Per unit width, it resists bending with stiffness *D* and stretching with stiffness *Y*, where

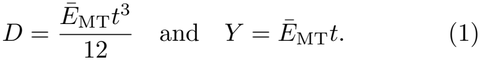

A point force on the wall forms a dent that fades along the axis over a length *ℓ*, set by the balance between the bending and stretching energies of the wall [26, 66] (*SI Appendix*, Fig. S10):

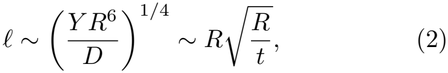

where ∼ denotes equality up to factors of order one. For a microtubule, *ℓ* ≈ 24 nm, about twice the radius. The corresponding indentation stiffness is

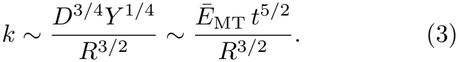

Both results follow earlier scaling analyses of AFM indentation of microtubules [26, 27].

To estimate the force at which the indented shell buckles, we use the classical theory of buckling of rings and shells under pressure. Under uniform external pressure, a ring buckles at *p*_ring_ = 3*D/R*^3^ [39, 40], and a buckle of axial length ∼ *ℓ* in a cylindrical shell requires a pressure of the same order [67, 68] (*SI Appendix*, Fig. S11). Treating the point force as this pressure acting over the dent, whose area is ∼ *Rℓ*, gives the scale of the buckling force under a local load:

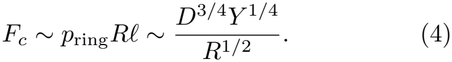

For bare microtubules, this gives *F*_*c*_ ∼ *kR* ≈ 0.78 nN with the measured *k* (provided below), within a factor of about 1.5 of the measured 0.52 ± 0.10 nN (mean ± s.d.). Because Eq. 4 does not fix the prefactor, we compare model and measurements only through the ratio of coated to bare buckling forces, in which the prefactor cancels (Eq. 7).

#### Coated wall

For loading times shorter than the coating’s relaxation time, we treat the coating as an elastic layer of thickness *h* and plate modulus *Ē*_TPX2_, and the coated wall locally as a flat two-layer plate. Using laminate theory [51, 69] (*SI Appendix*, Figs. S12 and S13), we compute the effective bending stiffness *D*_eff_ of the coated wall relative to that of the bare wall, *D*. Here *m* = *Ē*_TPX2_*/Ē*_MT_ is the ratio of the moduli, and *n* = *h/t* the ratio of the thicknesses. *D*_eff_ depends on whether the coating can slide over the wall. A slipping coating, which slides freely, adds only its own bending stiffness,

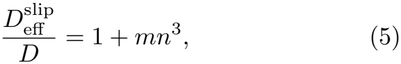

whereas a bonded coating, which cannot slide, bends with the wall as one plate and adds a lever-arm term [70]:

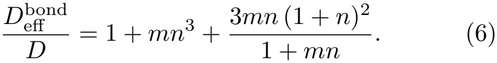

The coating also raises the stretching stiffness to *Y* (1 + *mn*) and, when bonded, shifts the neutral surface outward. For our coatings, *mn* ≤ 0.016, and we find that each changes *F*_*c*_ by less than 0.5%, so we neglect both (*SI Appendix*, section S2.10 and Fig. S14). If the coated shell buckles like a bare shell with bending stiffness *D*_eff_, Eq. 4 holds with *D* replaced by *D*_eff_ and the same prefactor, which then cancels in the normalized buckling force (coated divided by bare):

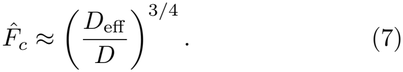

The lines in Fig. 4e show Eq. 7 for a slipping (Eq. 5) and a bonded (Eq. 6) coating, as functions of *h*.

#### Parameters and predictions

No parameter is fitted to the buckling forces (*SI Appendix*, Table S3). A linear fit over 2–6 nm to the averaged force–indentation curve of bare microtubules (Fig. 3e; *SI Appendix*, Fig. S15a) gives *k* = 0.069 N m^*−*1^. Writing *k* = *C E*_MT_*t*^5*/*2^*/R*^3*/*2^ with *C* = 1 (close to the finite-element value of 1.18) and *ν*_MT_ = 0.3 [26] gives *Ē*_MT_ ≈ 290 MPa (*E*_MT_ ≈ 264 MPa). A Hertz fit, 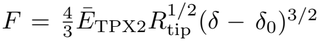, to the first 3 nm of the averaged force–indentation curve of microtubules coated at 650 nM TPX2, with tip radius *R*_tip_ = 20 nm and a free contact point *δ*_0_ [71– 73] (*SI Appendix*, Fig. S15b), gives *Ē*_TPX2_ ≈ 1.06 MPa (*E*_TPX2_ ≈ 0.79 MPa for *ν*_TPX2_ = 0.5). Hence *m* ≈ 0.0036 (95% confidence interval 0.0028–0.0046, bootstrapped over microtubules), which we assume is the same at all concentrations. For *h*, we use the mean coating thickness: 1.2, 2.1, 6.2 and 11.2 nm at 25, 100, 300 and 650 nM (*SI Appendix*, Table S2). These give predicted 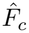 (from slipping to bonded) of 1.000–1.008, 1.002–1.024, 1.04–1.28 and 1.24–2.14, against measured values of 1.00, 1.05, 1.44 and 1.94 (*SI Appendix*, Table S4). The bands in Fig. 4e span the 95% confidence interval of *m*, so they reflect only the statistical uncertainty of the two moduli.

#### Sensitivity and limitations

Changing one parameter or fitting choice at a time (*SI Appendix*, Table S5) shows that the coating modulus is the largest source of uncertainty, followed by the coating thickness. In every case, however, the measured 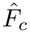 at 300 and 650 nM exceeds the slipping prediction. The model also neglects effects that act in opposite directions: variation of the local coating thickness, its compression during imaging and the larger effective contact area under the tip would make the measured reinforcement exceed the prediction, whereas shear across a thick, soft bonded coating [70] and the curvature of thick coatings would make the bonded prediction too high (*SI Appendix*, section S2.14).

### G. AI Usage

During the preparation of this work, the authors used Claude, ChatGPT, and Gemini to assist with planning, editing, writing, and coding. The authors reviewed, verified, and modified all outputs as needed and take full responsibility for the content of the manuscript.

## ACKNOWLEDGMENTS

We thank Jonghyun Hwang, Ryan MacElroy, Tachin Ruangkriengsin, Andrej Košmrlj, Avraham Moriel, Matthew Black, Mauricio Gomez, and all members of the Stone, Petry, and Shaevitz labs for helpful discussions and suggestions. We thank Clifford Brangwynne, Ashish Pandey, and the Omenn–Darling Bioengineering Institute for access to the AFM used in this study, and Ryan MacElroy for providing functionalized coverslips. J.P.d.S. was supported by the Omenn–Darling Bioengineering Institute Innovators (ODBI^2^) Postdoctoral Fellowship. This research was partially supported by the U.S. National Science Foundation Materials Research Science and Engineering Center at Princeton DMR-2614599. This research was also funded by NSF Grant AWD1007946, NIH Grant NIGMS 1R01GM141100-01A1, and the Eric and Wendy Schmidt Transformative Technology Fund at Princeton University.

## AUTHOR CONTRIBUTIONS

S.K.K. and J.P.d.S. conducted the experiments, developed the model, performed calculations, and analyzed the data. J.K. purified the protein and assisted with microscopy. H.A.S., S.P., and J.W.S. contributed to the research and supervised the study. All authors wrote and edited the manuscript.

## DATA, MATERIALS, AND SOFTWARE AVAILABILITY

The data and code that support the findings of this study will be deposited in a public repository upon publication. The materials used in this study are available from the corresponding authors upon reasonable request.

## SI APPENDIX

### S1. SUPPLEMENTARY EXPERIMENTAL DATA

**Fig. S1.**
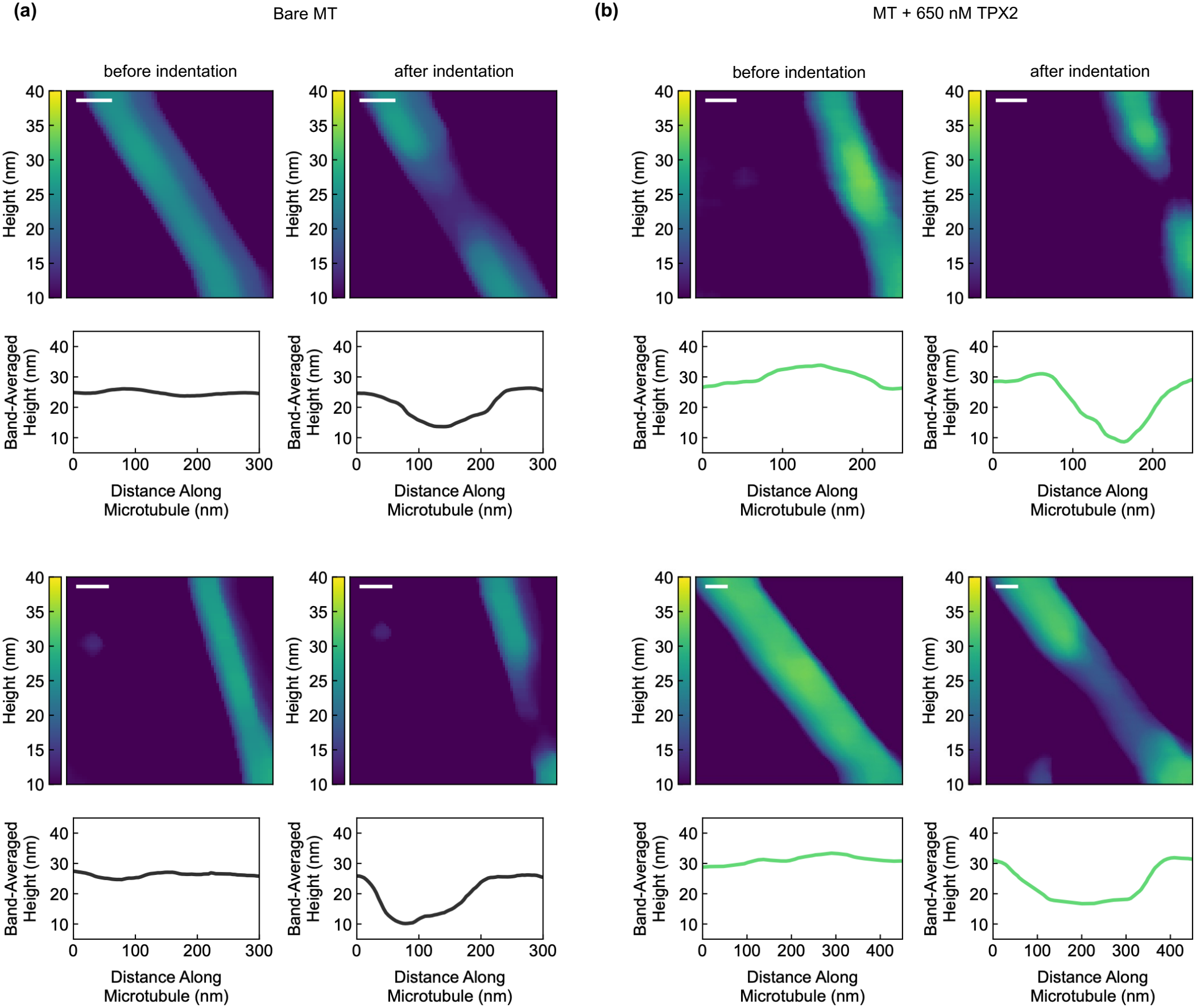
Indentation beyond buckling can damage microtubules. Topographic AFM images and height profiles before and after indentation of **(a)** bare microtubules and **(b)** microtubules with 650 nM TPX2. Indentation was performed beyond the buckling point, up to a maximum force of ∼2 nN. After indentation, the height near the indented site drops well below the ∼25 nm height of an intact bare microtubule, indicating damage. Height profiles are averaged over a band centered on the microtubule axis. Scale bars, 50 nm. See Methods.

**Fig. S2.**
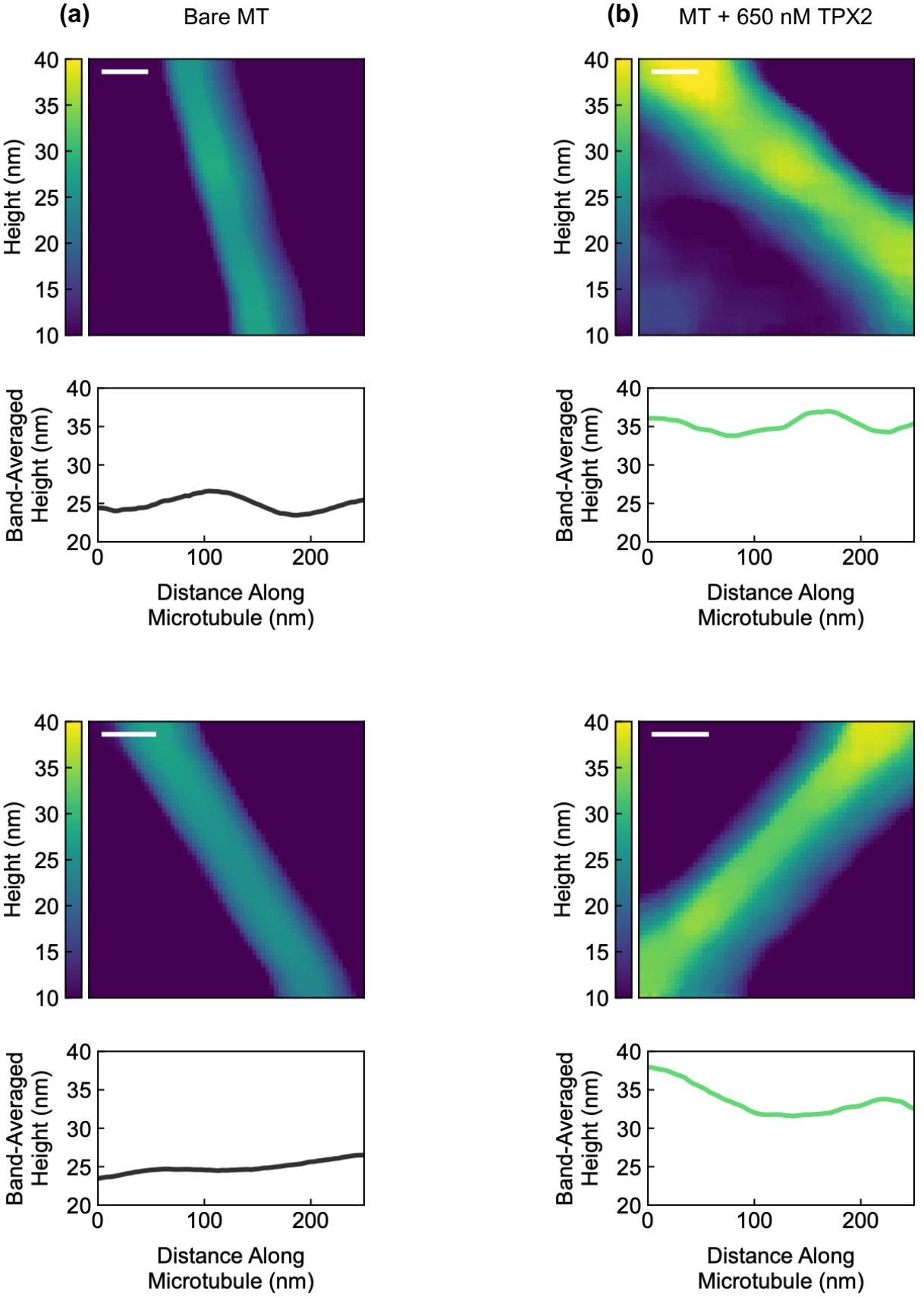
Additional AFM images and height profiles of bare and TPX2-coated microtubules. **(a)** Topographic AFM images and corresponding height profiles of two bare microtubules. Bare microtubules have a uniform height of ∼25 nm. **(b)** Topographic AFM images and corresponding height profiles of two microtubules with 650 nM TPX2. Coated microtubules are taller and uneven in height. All images are on the same color scale. Height profiles are averaged over a band centered on the microtubule axis. Scale bars, 50 nm. See Methods.

**Fig. S3.**
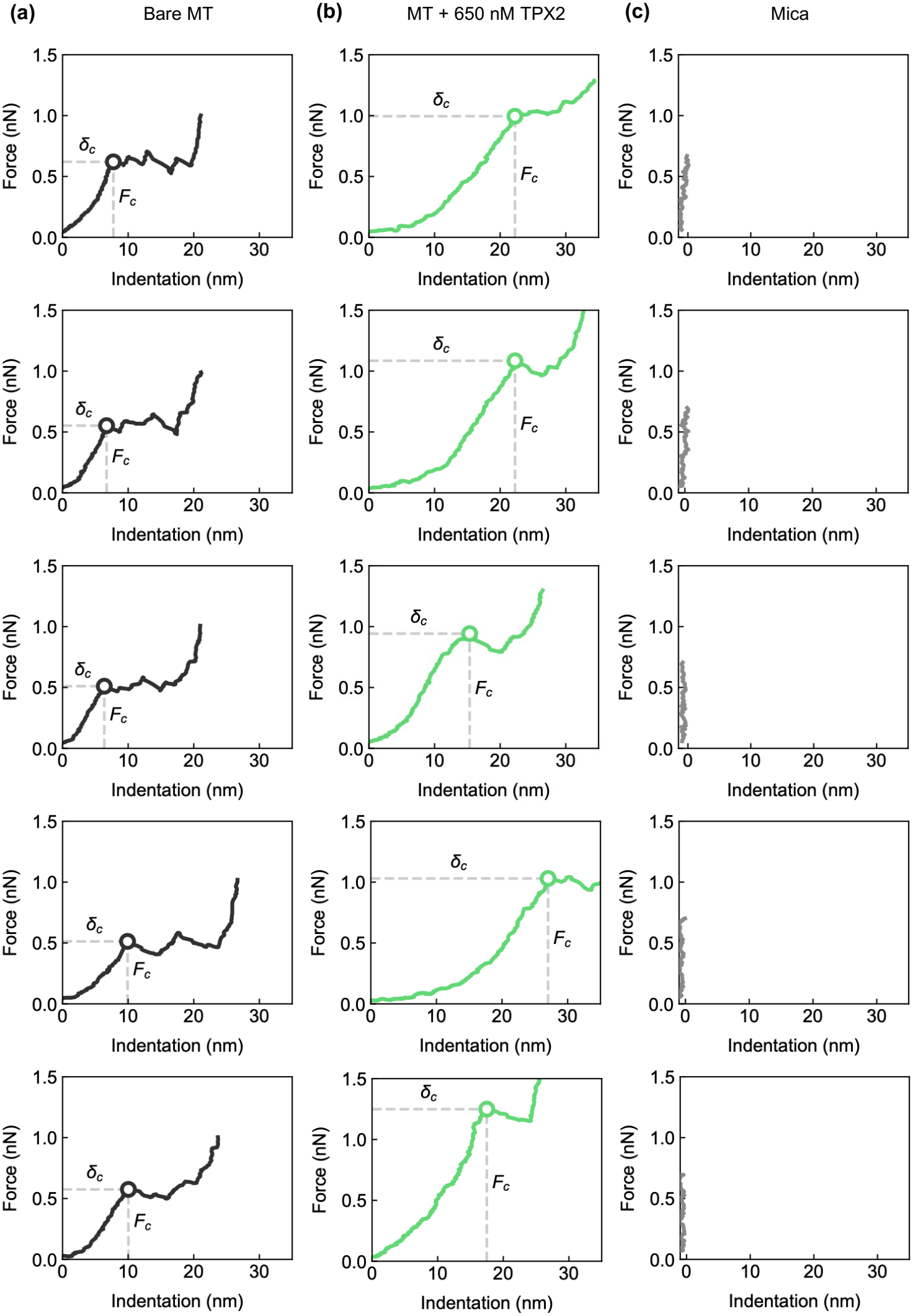
Additional force–indentation curves on bare and TPX2-coated microtubules along with control curves on mica. Force–indentation curves at 0.5 *µ*m s^*−*1^ on **(a)** bare microtubules, **(b)** microtubules with 650 nM TPX2 and **(c)** mica. Open circles, buckling point; dashed lines, *F*_*c*_ and *δ*_*c*_. Coated microtubules buckle at higher forces and larger indentations than bare microtubules. On mica, the indentation remains close to zero, confirming that the cantilever deflection is correctly subtracted. See Methods.

**Fig. S4.**
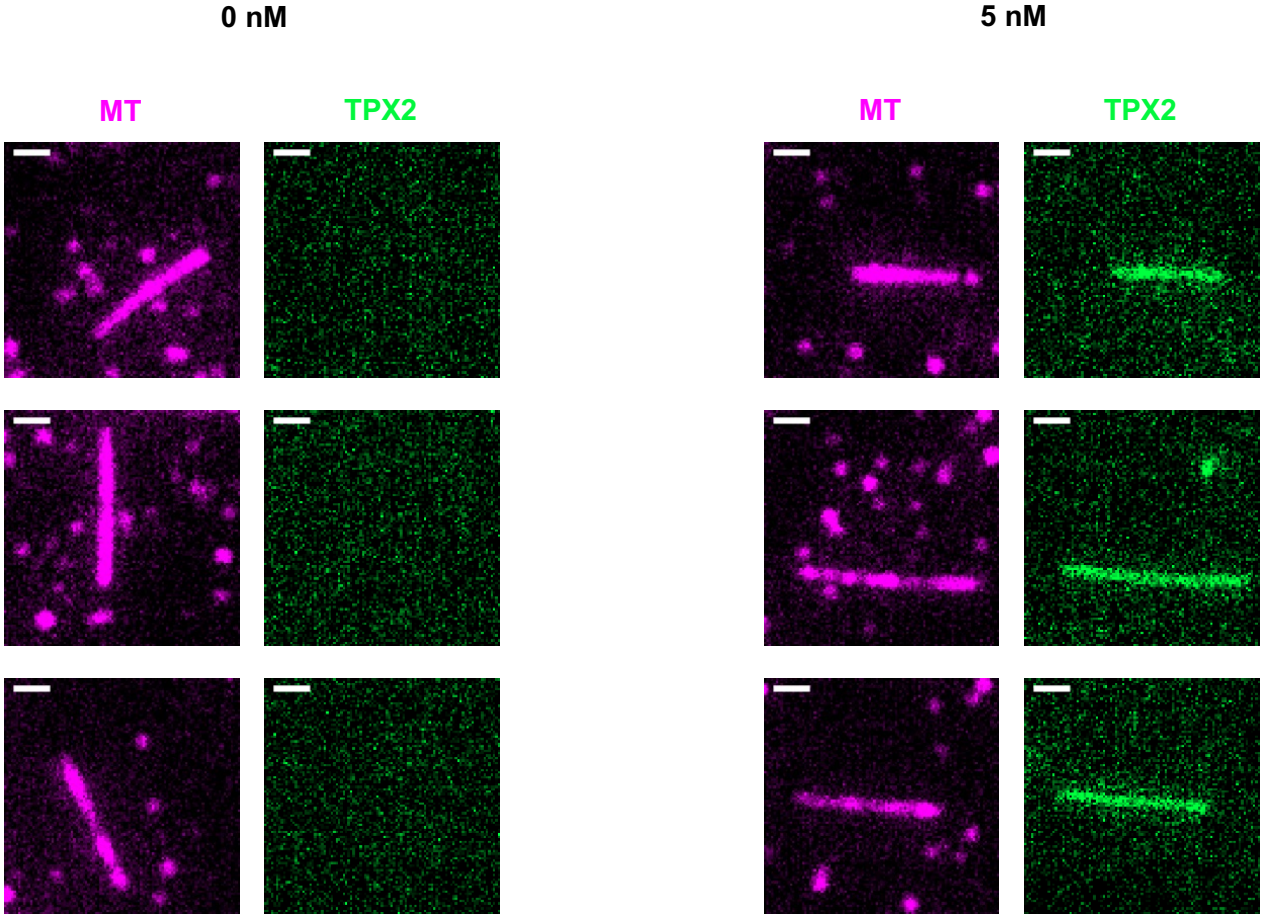
TPX2 binds microtubules at low concentrations below bulk saturation. TIRF images of microtubules (magenta) and TPX2 (green) at 0 nM TPX2 (left pairs) and 5 nM TPX2 (right pairs). Three examples of each are shown. TPX2 is visible along microtubules at 5 nM, an order of magnitude below the reported bulk saturation concentration (∼50– 200 nM) [14, 42], whereas no signal is detected at 0 nM. All images are shown with the same contrast per channel. Scale bars, 1 *µ*m. See Methods.

**Fig. S5.**
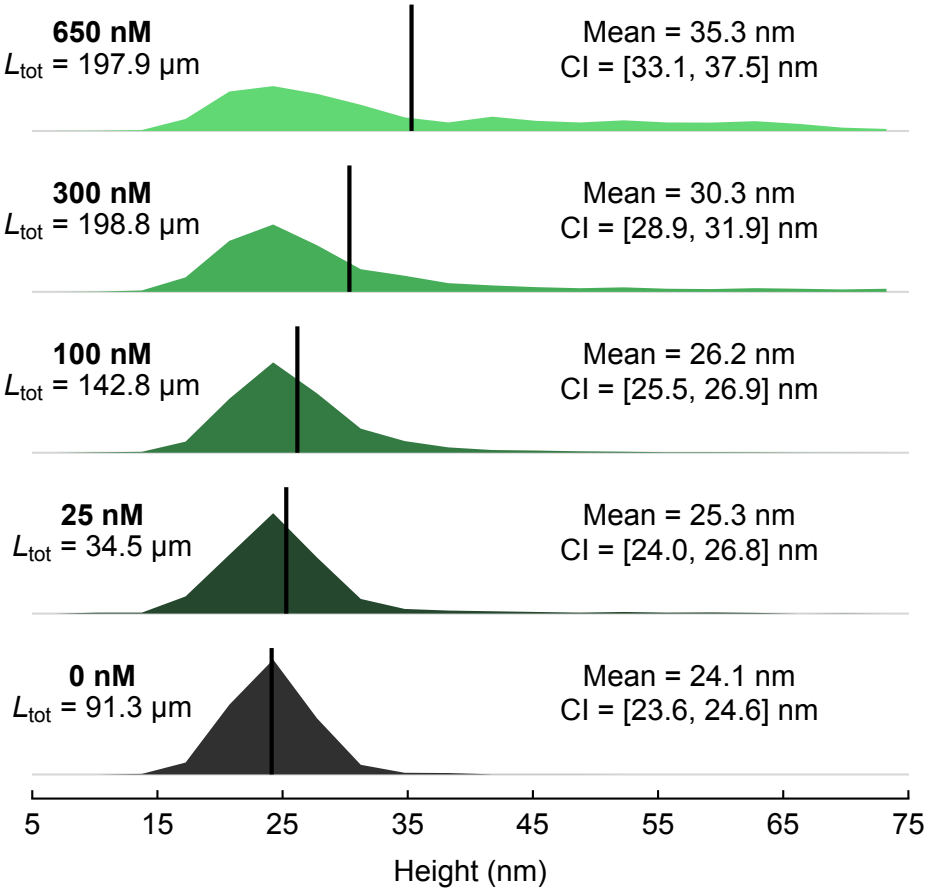
Pooled height distributions along microtubules. Distributions of AFM heights along microtubules at 0–650 nM TPX2, pooled over many microtubules at each concentration (heights include the microtubule). Vertical lines, mean heights, given with bootstrapped 95% confidence intervals; *L*_tot_, total microtubule length analyzed. See Methods.

**Fig. S6.**
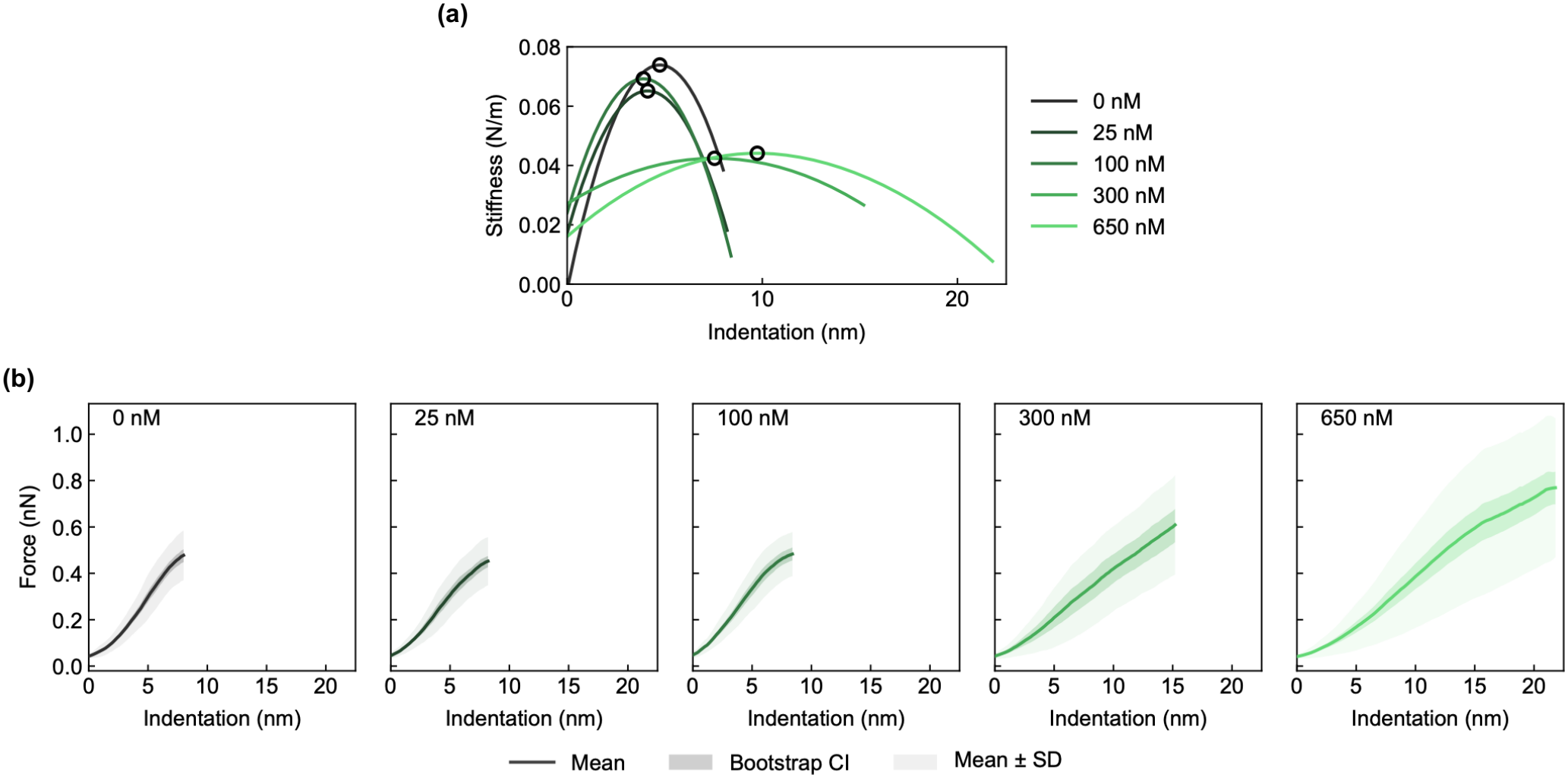
Indentation stiffness of coated microtubules and averaged force–indentation curves. **(a)** Numerically computed slope of a cubic spline fit of the averaged force–indentation curves (Fig. 3e; Fig. S6b) versus indentation at 0–650 nM TPX2. Open circles, maximum slope *k*_max_ (Fig. 3f). **(b)** Averaged force–indentation curves on microtubules at 0–650 nM TPX2, truncated at the mean buckling indentation *δ*_*c*_ at each concentration. Colored lines, mean; dark shading, bootstrapped 95% confidence intervals; light shading, mean ± s.d. See Methods.

**Fig. S7.**
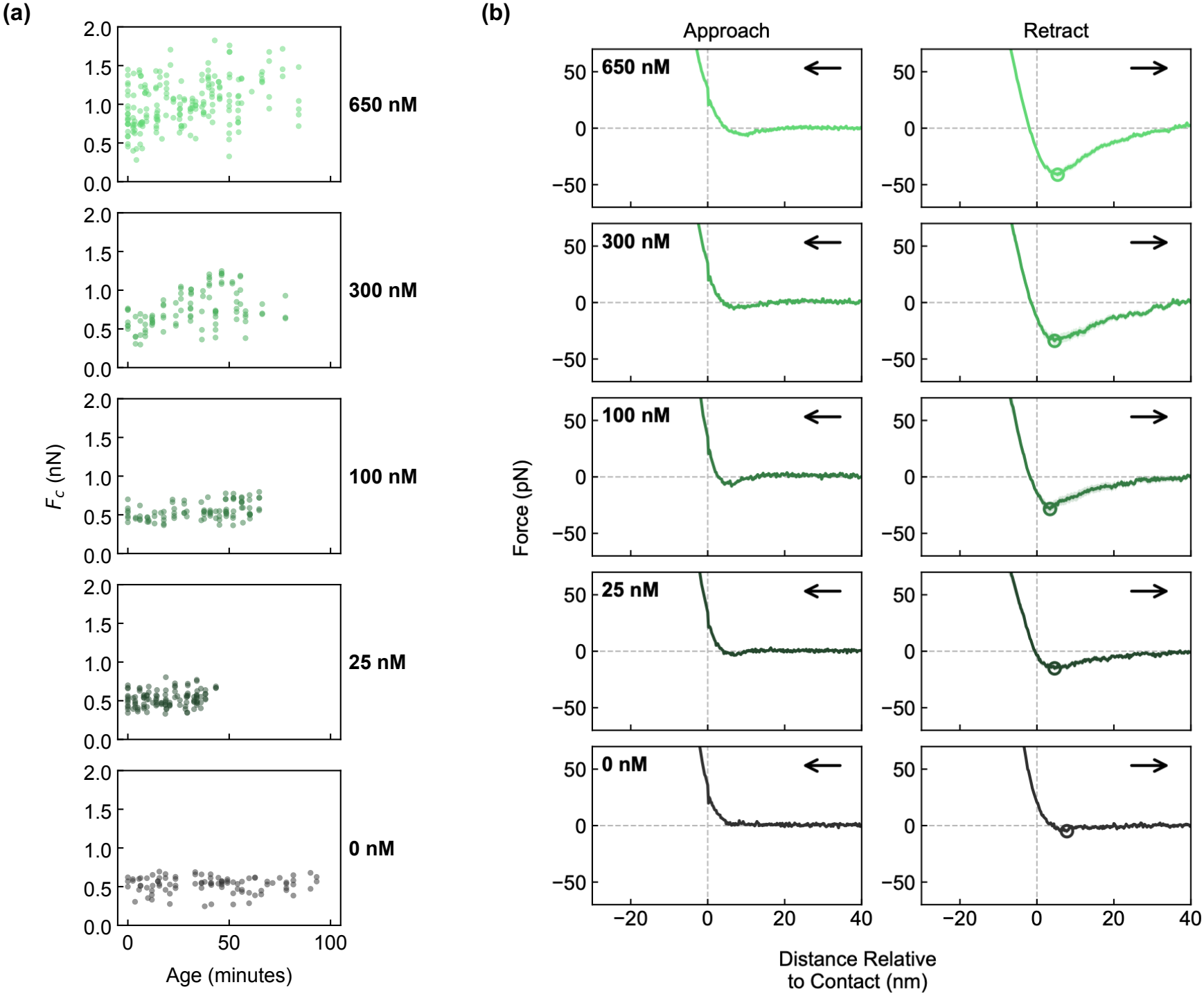
Buckling force versus coating age, and tip-sample adhesion. **(a)** Buckling force *F*_*c*_ versus time after TPX2 addition at 0–650 nM TPX2. Each point is from one force–indentation curve; same curves as Fig. 3a. At 650 nM, *F*_*c*_ spans a wide range at all times, from near the bare value to well above it, consistent with variation in local coating thickness. The apparent rise at 300 nM likely reflects TPX2 accumulating into thicker patches over time, and may be exaggerated because fewer curves were recorded in the first ∼20 min. **(b)** Averaged approach (left) and retract (right) curves (shading, s.d.) near contact at 0–650 nM TPX2, plotted against distance from the contact point; arrows, direction of tip motion; same curves as Fig. 3e and Fig. S6b. Open circles, pull-off force (minimum of the retract curve), which stays below ∼50 pN. The largest pull-off force (∼42 pN) gives a surface tension *γ* ≈ *F/*(4*πR*_tip_) = 0.17 mN m^*−*1^ (nominal *R*_tip_ = 20 nm; Methods), consistent with previous measurements on TPX2 [14]. See Methods.

**Fig. S8.**
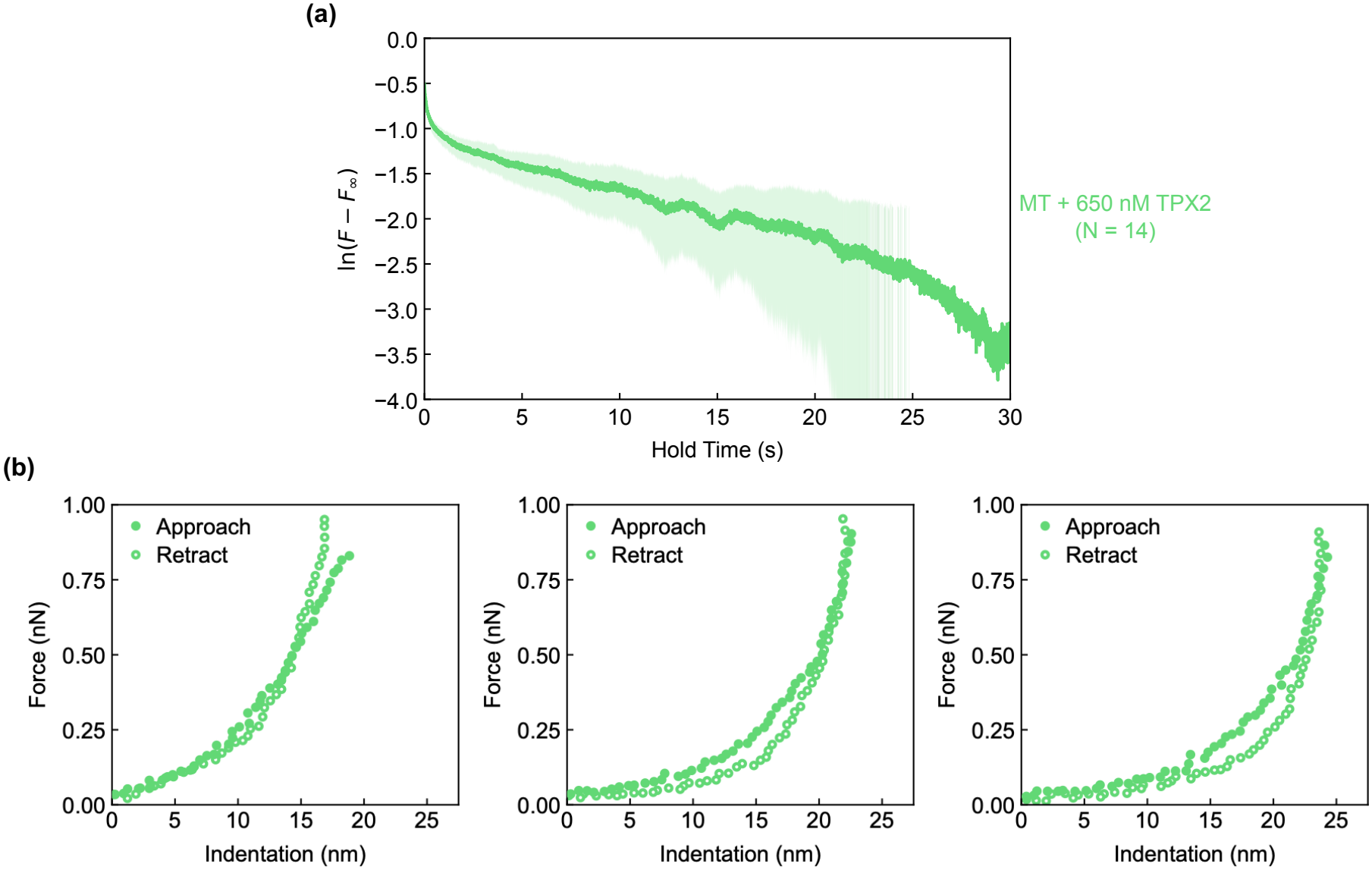
Force relaxation curve and approach–retract curves on TPX2-coated microtubules. **(a)** Force relaxation on microtubules coated with 650 nM TPX2 (*N* = 14; same data as Fig. 4a), plotted as ln(*F* − *F*_*∞*_) against hold time, where *F* is the normalized force and *F*_*∞*_ the plateau of the offset single-mode Maxwell fit. After an initial fast drop, ln(*F* − *F*_*∞*_) falls approximately linearly over most of the hold, consistent with one dominant timescale (apparent relaxation time *τ* = 15.6 s, 95% CI 7.2–47.1 s). Line, mean; shading, bootstrapped 95% confidence interval of the normalized force (Fig. 4a), with *F*_*∞*_ fixed at its fitted value. After ∼21 s, the lower bound falls to *F*_*∞*_ at many times, where ln(*F* − *F*_*∞*_) is undefined; the shading is drawn only where defined, leaving gaps, and is mostly absent after ∼25 s. **(b)** Approach (filled circles) and retract (open circles) curves on coated microtubules (650 nM TPX2) at 0.5 *µ*m s^*−*1^, below *F*_*c*_. Approach and retract curves show little hysteresis, indicating elasticity; small crossings and misalignment reflect drift and noise. See Methods.

**Table S1.** Buckling measurements at each TPX2 concentration. Force–indentation curves at 0.5 *µ*m s^*−*1^. Number of individual curves, microtubules and samples (separate preparations, each with fresh mica, its own microtubule and TPX2 additions, and a new cantilever) analyzed at each concentration. Buckling force *F*_*c*_ and buckling indentation *δ*_*c*_ at the buckling point, the first abrupt change in slope of each curve; *δ*_*c*_ is measured from the contact point. Mean and s.d. over all curves, pooled across microtubules; 95% bootstrap confidence interval of the mean. See Methods.

| TPX2 (nM) | Counts |  |  | Buckling force *F<sub>c</sub>* (nN) |  |  | Buckling indentation *δ<sub>c</sub>* (nm) |  |  |
|  | Curves | Microtubules | Samples | Mean | s.d. | 95% CI | Mean | s.d. | 95% CI |
|---|---|---|---|---|---|---|---|---|---|
| 0 | 92 | 37 | 2 | 0.524 | 0.102 | [0.500, 0.544] | 8.00 | 1.71 | [7.66, 8.37] |
| 25 | 115 | 34 | 4 | 0.525 | 0.103 | [0.498, 0.551] | 8.36 | 2.47 | [7.65, 9.06] |
| 100 | 96 | 28 | 2 | 0.548 | 0.109 | [0.511, 0.586] | 8.49 | 2.43 | [7.82, 9.20] |
| 300 | 99 | 23 | 2 | 0.754 | 0.239 | [0.662, 0.841] | 15.36 | 5.67 | [13.33, 17.47] |
| 650 | 197 | 56 | 7 | 1.015 | 0.304 | [0.943, 1.087] | 21.92 | 10.46 | [19.28, 24.65] |

**Table S2.**
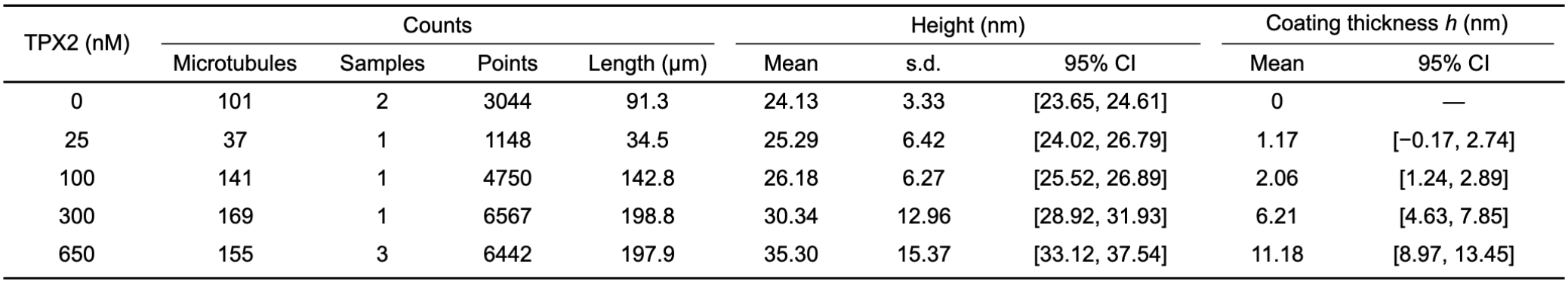
Coating topography and thickness at each TPX2 concentration. Individual microtubules, samples, height profile points and total microtubule length analyzed at each concentration. Height of the microtubule including its coating, sampled along a band averaged across the microtubule ridge, relative to a local baseline in images, with contact detected at a 75 pN threshold; mean and s.d. over all points, pooled across microtubules, with 95% bootstrap confidence interval of the mean. Mean coating thickness *h*, the mean height at each concentration minus that of bare microtubules, with 95% bootstrap confidence intervals; coated and bare microtubules resampled independently. Bare microtubules define *h* = 0. See Methods.

### S2. SUPPLEMENTARY THEORY

#### Modeling Local Indentation and Buckling of Condensate-Coated Microtubules

The model combines standard results from the theory of thin cylindrical shells, plates and layered plates [39, 51, 74, 75], which we present as scaling arguments for completeness. To our knowledge, what is new is the estimate of the buckling force of a cylindrical shell under a local force, which we build from the buckling of shells under uniform pressure, and its application to microtubules coated by a soft layer.

##### S2.1. Problem Setup: Indentation of a Cylindrical Shell

We first consider the local indentation of a thin cylindrical shell. A long, hollow cylindrical shell is pushed by a local force *F*, which produces a dent (Fig. S9a). We treat this force as acting at a point; a load spread over a region small compared with the dent has the same effect, up to order-one factors. The cylinder has mid-surface radius *R* and wall thickness *t* ≪ *R* (Fig. S9b). We treat the wall as a uniform elastic material with Young’s modulus *E* and Poisson ratio *ν*. Under load, the wall behaves like a thin plate [74, 75] with plate modulus 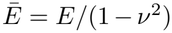 and resists two kinds of deformation (Fig. S9b): bending, with stiffness *D*, and stretching, with stiffness *Y*, both per unit width, where

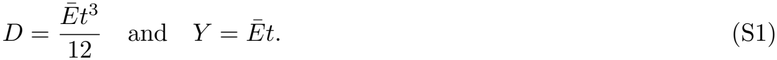

Their ratio, *D/Y* = *t*^2^*/*12, is much smaller than *R*^2^, the square of the other length scale in the problem. As a result, deforming the wall of a thin shell by bending costs far less energy than deforming it by the same amount through stretching. This is why a sheet of paper readily wrinkles and curls but is difficult to stretch.

**Fig. S9.**
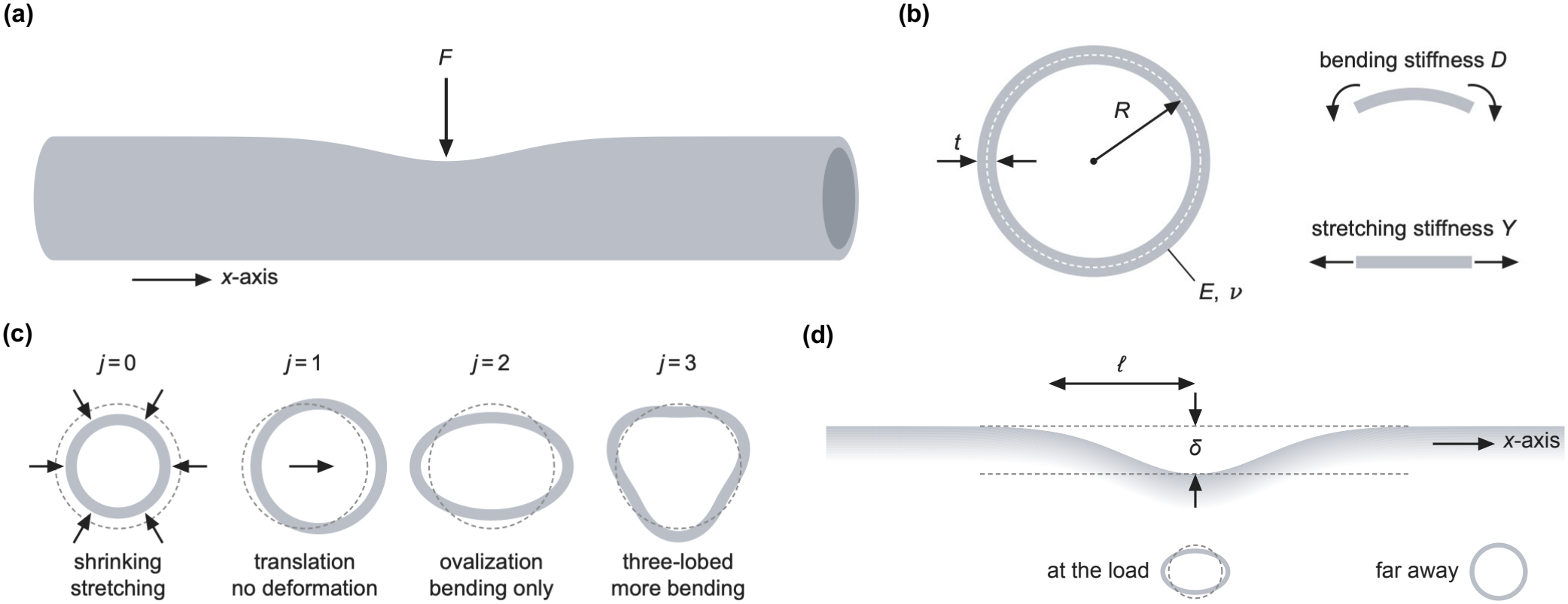
A thin cylindrical shell under a point force. **(a)** A long, hollow cylindrical shell is pushed by a local force *F* perpendicular to its axis (the *x*-axis), producing a dent. **(b)** Cross-section of the shell, with mid-surface radius *R* (white dashed circle) and wall thickness *t* ≪ *R*. The wall is a uniform elastic material with Young’s modulus *E* and Poisson ratio *ν*, and resists bending with stiffness *D* and stretching with stiffness *Y*, per unit width (Eq. S1). **(c)** Simple shape changes of a ring, *r*(*θ*) = *R* (1 + *a* cos(*jθ*)) with |*a*| ≪ 1; the dashed circle is the undeformed ring. Shrinking (*j* = 0) changes the perimeter and stretches the wall. Translation (*j* = 1) is a rigid-body motion and costs no energy. Ovalization (*j* = 2) and deformation into the three-lobed shape (*j* = 3) keep the perimeter fixed and cost only bending energy, with higher *j* costing more. **(d)** Side view of the top of the shell near the load. The wall is pushed in by a depth *δ* (dashed lines: undeformed wall and bottom of the dent), and the dent fades along the cylinder axis over a length *ℓ*. The cross-section is ovalized at the load and circular far from it. Deformations in (a), (c) and (d) are exaggerated for visibility.

A cylindrical shell can be thought of as many circular rings joined side by side, so the response of a single ring to a local force gives insight into how the overall shell behaves. Fig. S9c shows simple shape changes of a ring of radius *R*, described by *r*(*θ*) = *R* (1 + *a* cos(*jθ*)), where *r* is the distance from the ring’s original center at polar angle *θ*, the integer *j* labels the mode of deformation, and |*a*| ≪ 1 is a small dimensionless amplitude. Shrinking (*j* = 0) changes the perimeter and so stretches the wall. Translation (*j* = 1) is a rigid-body motion and costs neither bending nor stretching energy. Ovalization (*j* = 2) and formation of the three-lobed shape (*j* = 3) keep the perimeter fixed to first order in *a* and cost only bending energy, with higher *j* costing more because the wall is more strongly curved. Since thin shells prefer to bend rather than stretch, the cross-section responds to a point force mainly by ovalizing (*j* = 2), the simplest change of shape that avoids stretching.

At the loading point, the shell behaves like the ring (Fig. S9d): the wall is pushed in by a depth *δ* and the cross-section flattens into an oval. Far from the load, however, the cross-section is still circular, so the oval must fade back into a circle along the cylinder axis over some length scale *ℓ*. Because neighboring rings are joined, this fading stretches the wall along the cylinder axis (the *x*-axis). Bending therefore favors a short, localized dent (less of the shell is bent), whereas stretching favors a long, gentle fade. The shell selects the *ℓ* that minimizes the total energy. As in previous work [26, 27], scaling arguments then give *ℓ*, the optimal dent length, and the stiffness *k* of the shell under indentation, which we outline below.

##### S2.2. Scaling of Optimal Dent Length and Indentation Stiffness

From here on the symbol ∼ denotes equality up to numerical factors of order one, which we omit. To find *ℓ*, we minimize the total elastic energy, the sum of the bending and stretching energies [74]. These scale as

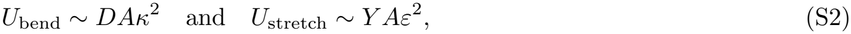

where *A* is the area of the wall that deforms, *κ* is the change in curvature of the wall, and *ε* is the strain along the axis of the cylinder. We estimate each in turn, anticipating that *ℓ* ≫ *R*, which we check below. *Area A:* The ovalization involves the whole cross-section (the top flattens and the sides bulge), so the deformed region wraps around the circumference and extends a distance *ℓ* along the axis, giving *A* ∼ *Rℓ. Curvature κ:* Around the circumference, the wall is deflected by ∼ *δ* over an arc of length ∼ *R*, which changes its curvature by *κ* ∼ *δ/R*^2^. The wall also curves along the axis, by ∼ *δ/ℓ*^2^, and twists, by ∼ *δ/*(*Rℓ*), but both are smaller by powers of *R/ℓ* and are neglected. *Axial strain ε:* Imagine lines drawn on the wall along the axis of the cylinder and around it, crossing at right angles (Fig. S10a). To ovalize without changing its perimeter, each ring slides material around the circumference, from the flattened top and bottom toward the sides, by ∼ *δ*. This sliding is largest at the load and vanishes far from it, so the lines along the cylinder axis tilt relative to the rings by an angle *α* ∼ *δ/ℓ*, which equals the shear strain (Fig. S10b). The wall can remove this shear strain if each ring also tilts by the angle *α*, so that the lines and rings again cross at right angles (Fig. S10c). Going around a tilted ring, each point is shifted slightly along the cylinder axis relative to its neighbor. The ring’s axial position changes at a rate *α* ∼ *δ/ℓ* per unit length of arc, and the tilt keeps the same sign over a quarter turn, an arc of length ∼ *R* (it reverses at the top, sides and bottom, where the sliding reverses). The axial shifts therefore add up over that arc to a displacement *u* ∼ *αR* ∼ *Rδ/ℓ*. Rings near the load are displaced more than rings far from it, so neighboring rings are displaced by different amounts, and the wall between them is stretched or compressed along the axis. The strain is the change in *u* over the length *ℓ* along which it varies: *ε* ∼ *u/ℓ* ∼ *Rδ/ℓ*^2^. Although shear and axial stretching have comparable stiffnesses, the axial strain, ∼ (*R/ℓ*)(*δ/ℓ*), is smaller than the shear strain it replaces, ∼ *δ/ℓ*, lowering the energy by a factor ∼ (*R/ℓ*)^2^; hence tilting the rings is preferred [75]. To summarize, in line with previous work [26, 27], we find

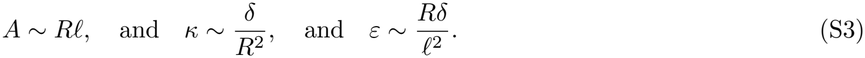

Treating *ℓ* as a free parameter, the total energy therefore scales as

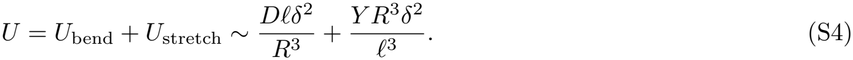

The bending term grows with *ℓ*, while the stretching term falls with *ℓ* (Fig. S10d). The dent length selected by the shell, which is optimal, is the value that minimizes *U* ; setting *dU/dℓ* = 0 (at fixed *δ*) gives

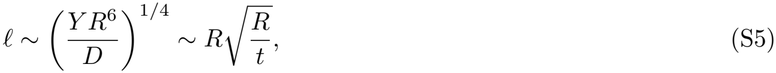

where we used *D/Y* = *t*^2^*/*12. For a thin shell (*R* ≫ *t*), we see that *ℓ* ≫ *R*, as assumed. For microtubules, 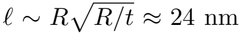, so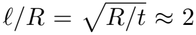: this separation is modest, and the neglected terms are smaller only by (*R/ℓ*)^2^ ≈ 0.2 (Assumptions and Limitations). Below, we will see that the shell also buckles over a length of order *ℓ*. Substituting *ℓ* back into Eq. S4 gives *U* ∼ *D*^3*/*4^*Y* ^1*/*4^*δ*^2^*/R*^3*/*2^. Because *U* is quadratic in *δ*, the shell responds to small indentations as a linear spring, and we can write 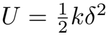, where the indentation stiffness *k* is given by

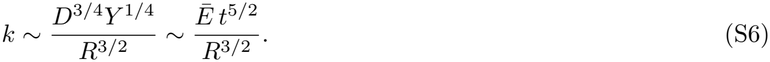

These scalings agree with previous work on modeling the indentation of microtubules [26, 27] using thin shell theory, and with the analytic solution for a thin cylinder under concentrated loads [66].

**Fig. S10.**
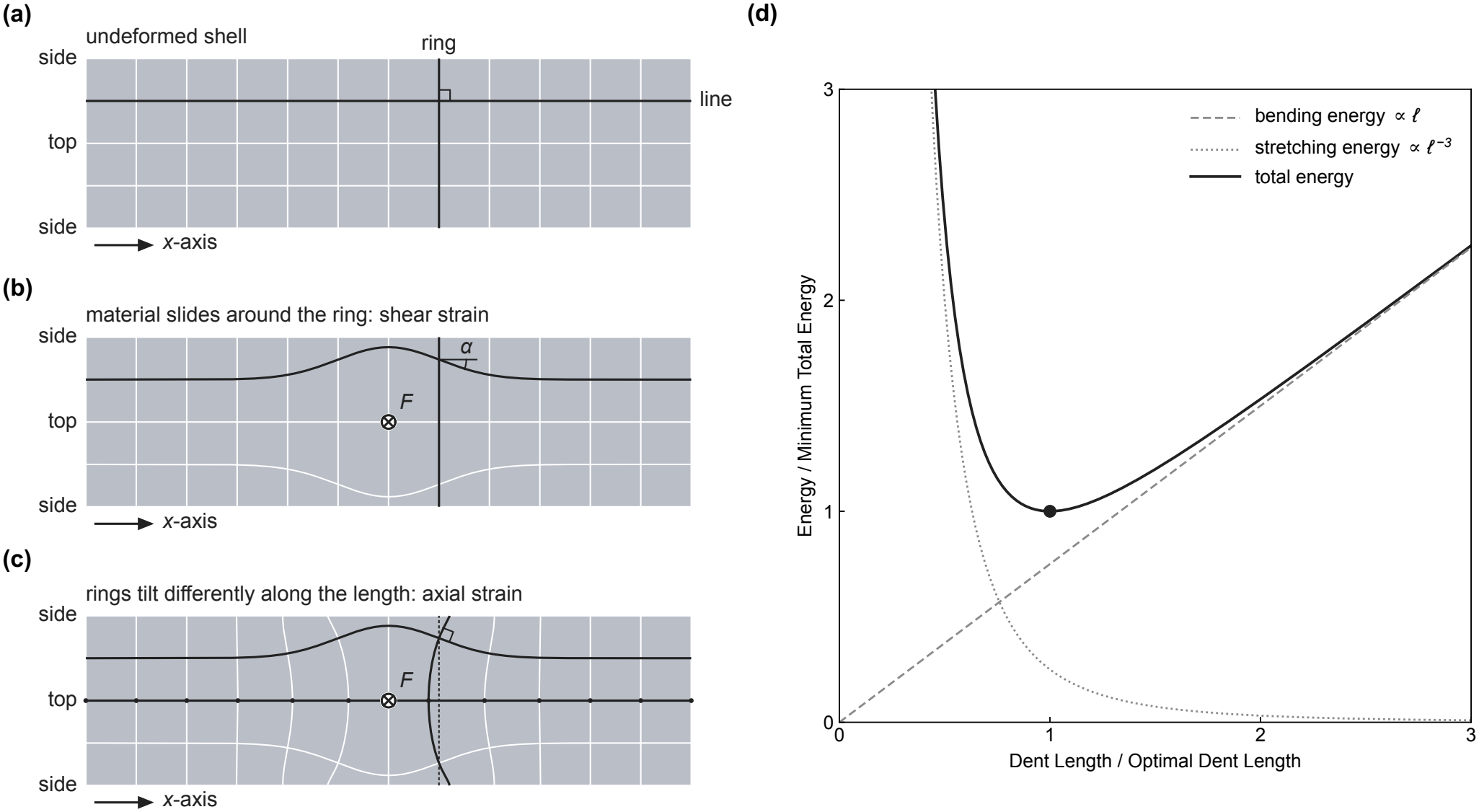
Axial strain and optimal dent length. **(a)** The wall of the undeformed shell unrolled flat, from one side over the top to the other, with *x* running along the cylinder axis. Lines drawn along the cylinder axis (horizontal) and rings drawn around it (vertical) cross at right angles. **(b)** Effect of a local force *F* (denoted by ⊗, at the center). To ovalize at fixed perimeter, each ring slides material around the circumference, from the flattened top and bottom toward the sides. The sliding is largest at the load and vanishes far from it, so the lines along the cylinder axis tilt relative to the rings by an angle *α*, which is the shear strain. **(c)** If each ring tilts by the same angle *α*, shear can be avoided, and the right angles are restored (dashed line: ring before tilting). Rings at different distances from the load tilt by different amounts, so the spacing between neighboring rings changes (dots on the top line), leading to axial strain, which is energetically cheaper than shear strain and hence preferred. Panels (a)–(c) are a schematic based on the linear ovalization mode (*j* = 2 in Fig. S9c), with an illustrative profile along the cylinder axis. Displacements are exaggerated for visibility. **(d)** Bending energy (∝ *ℓ*), stretching energy (∝ *ℓ*^*−*3^) and their sum, the total energy, all normalized by the minimum total energy and plotted against the dent length *ℓ* normalized by its optimal value (Eq. S5), which minimizes the total energy (black dot). These normalized curves are the same for any thin shell.

##### S2.3. Buckling Pressure of Rings and Shells

Previous work has described the linear response of a thin cylindrical shell to a local force analytically [26, 66] and has studied buckling experimentally and with finite-element simulations [26, 27]. The buckling of a cylindrical shell under a local force is a challenging problem, and, to the best of our knowledge, no simple closed-form analytical estimate of its threshold is available. We therefore develop a scaling model to estimate the buckling threshold, building on the well-studied buckling of rings and shells under uniform pressure [39, 40, 75]. We start with a ring under uniform external pressure, then move to a long cylindrical shell under uniform pressure whose buckle varies along the axis, and finally extend these results to a local force, using scaling arguments to justify this extension.

Consider a ring (unit-length slice of a long cylindrical shell) under uniform external pressure *p* (Fig. S11a). Of all closed curves with a given perimeter, the circle encloses the largest area. Ovalizing the ring by an amount *δ* at fixed perimeter therefore reduces the area it encloses by ∼ *δ*^2^, so the volume enclosed by the shell decreases by Δ*V* ∼ *δ*^2^ per unit length, and the pressure does work *p* Δ*V* ∼ *pδ*^2^ per unit length. Ovalizing also bends the wall, with curvature change *κ* ∼ *δ/R*^2^ (Eq. S3) over a wall area ∼ *R* per unit length, which costs bending energy ∼ *Dκ*^2^*R* ∼ *Dδ*^2^*/R*^3^ per unit length. For small ovalization (*δ* ≪ *R*), the change in total energy of the ring per unit length, which is the increase in stored bending energy minus the work done by the pressure, is therefore given by

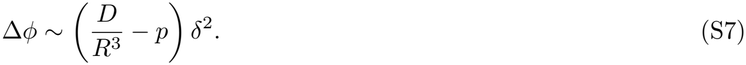

For *p < D/R*^3^, it is seen that Δ*ϕ >* 0: any small ovalization costs energy, and the ring prefers to return to a circle. At *p* ∼ *D/R*^3^, however, Δ*ϕ* vanishes and small ovalization costs no energy, therefore this corresponds to the buckling threshold. For *p > D/R*^3^, we have Δ*ϕ <* 0, so the ring prefers to ovalize further. Equivalently, the effective stiffness of the ring against ovalizing, *k*_oval_ = d^2^Δ*ϕ/*d*δ*^2^ ∼ *D/R*^3^ − *p*, vanishes at the buckling threshold. The complete calculation [39, 40] gives a threshold (*j*^2^ − 1)*D/R*^3^ for each ring mode *j* ≥ 2; the oval (*j* = 2) has the lowest threshold and buckles first, so the ring buckling pressure is

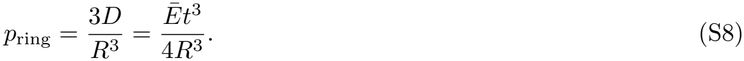

When the ring ovalizes, it keeps its perimeter fixed, so the wall bends but does not stretch, and *p*_ring_ depends only on the bending stiffness *D*. In a long cylindrical shell, a buckle can also vary along the axis, which stretches the wall, as we discuss next.

**Fig. S11.**
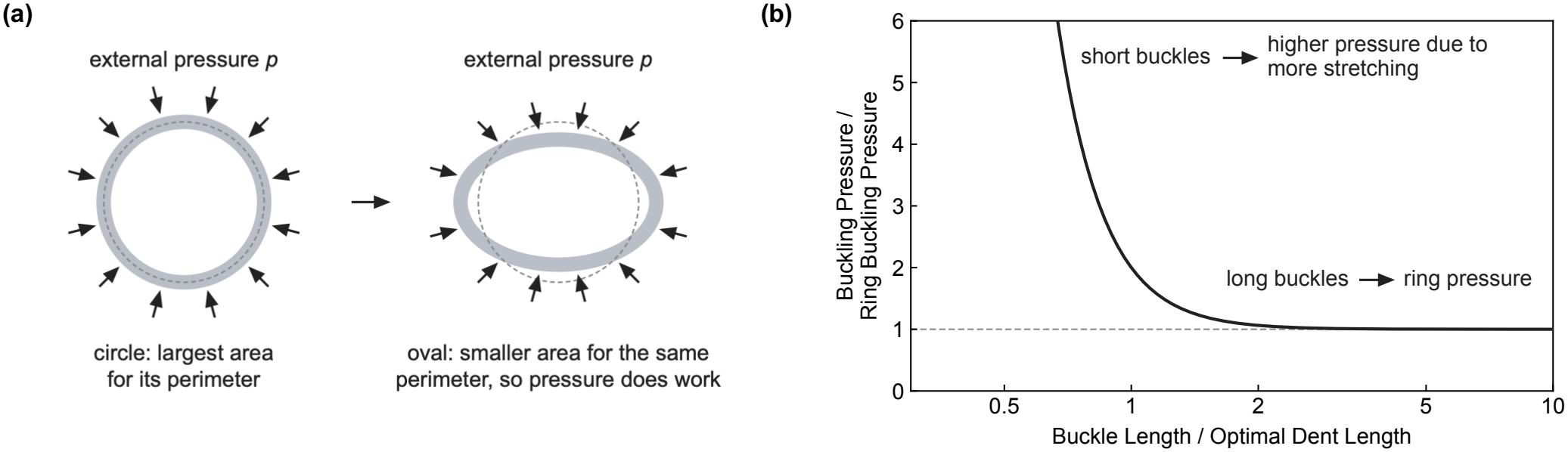
Buckling of a ring and a thin cylindrical shell under uniform external pressure. **(a)** A ring under uniform external pressure *p*. Of all closed curves with a given perimeter, the circle encloses the largest area; ovalizing at fixed perimeter reduces the enclosed area, so the pressure does work, while bending of the wall resists. The ring buckles when the work gained exceeds the bending cost, at the ring buckling pressure *p*_ring_ (Eq. S8). Dashed circles: undeformed ring; deformation exaggerated for visibility. **(b)** Buckling pressure of a buckle that varies along the cylinder axis over a length *L*, normalized by *p*_ring_, against *L* normalized by the optimal dent length *ℓ* (Eq. S9). Long buckles form at essentially the ring pressure (dashed line). Short buckles need a higher pressure, because varying quickly along the axis stretches the wall. The curve is a scaling estimate, so *ℓ* sets the scale of the crossover rather than its exact position.

Consider a long cylindrical shell under uniform pressure, and a buckle with the same oval cross-section as the ring, but with an amplitude that varies along the axis over a length *L*, with peak value *δ*. Unlike the optimal dent length *ℓ*, which the shell selects in its linear response to a local force, *L* is a trial buckle length that we leave free for now. We find below that under a local force the shell buckles over a length *L* ∼ *ℓ*. Such a buckle not only bends the wall but also stretches it along the axis, in the same way as the dent under a local force (Fig. S10). The buckle bends a wall area ∼ *RL*, which costs ∼ *Dδ*^2^*L/R*^3^, and stretches it, which costs ∼ *Y R*^3^*δ*^2^*/L*^3^. The enclosed volume decreases by ∼ *δ*^2^*L*, so the pressure does work ∼ *pδ*^2^*L*. Per unit length of the buckle, the change in total energy therefore becomes Δ*ϕ* ∼ (*D/R*^3^ + *Y R*^3^*/L*^4^ − *p*) *δ*^2^, which vanishes at the buckling pressure

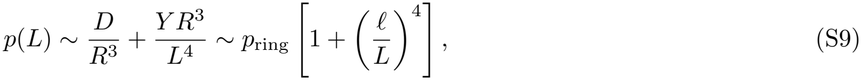

where *ℓ* is the optimal dent length (Eq. S5). Buckles shorter than ∼ *ℓ* stretch the wall strongly and need a pressure well above *p*_ring_, whereas for buckles longer than a few *ℓ* the stretching is negligible and the pressure is close to *p*_ring_ (Fig. S11b). The lowest buckling pressure, *p*_ring_, is that of a uniform oval (*L* → ∞). In practice, long submarine pipes under uniform pressure often tend to buckle locally at first, around regions with imperfections, and then spread axially [76]. Analyses that assume such a localized buckle [67, 68] produce results that are consistent with our estimate: the buckle extends along the axis over a length 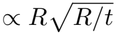, the scale of *ℓ*, and its buckling pressure scales as *Ē*(*t/R*)^3^, of order *p*_ring_.

##### S2.4. Summary

Below we summarize the results from previous sections. The mechanical behavior of the shell under load depends on two energies of the wall: bending, with stiffness *D*, and stretching, with stiffness *Y*. Because *D/Y* ≪ *R*^2^ (Eq. S1; Fig. S9b), stretching the wall takes far more energy than bending it, so the shell deforms by bending wherever it can.

i. Under a local force, the shell forms a dent: the cross-section ovalizes, which involves only bending, and the oval fades along the axis over a length *ℓ*, which also stretches the wall (Figs. S9a,c,d and S10a,b,c). The balance between the bending energy and stretching energy sets the dent length, 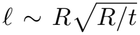 (Eq. S5; Fig. S10d), and the indentation stiffness, *k* ∼ *D*^3*/*4^*Y* ^1*/*4^*/R*^3*/*2^ (Eq. S6).
ii. Under uniform pressure, a ring buckles into an oval at *p*_ring_ = 3*D/R*^3^, set by bending alone (Eq. S8; Fig. S11a).
iii. In a long shell under uniform pressure, a buckle that fades along the axis over a length *L* also stretches the wall, so its buckling pressure is above *p*_ring_: well above it for *L* ≲ *ℓ*, and close to it for *L* ≫ *ℓ* (Eq. S9; Fig. S11b).

The dent under a local force therefore has the form of a pressure buckle of length *L* ∼ *ℓ*: an oval cross-section that fades along the axis, with an energy set by the same balance between bending and stretching. We use this connection to estimate the buckling force under a local force.

##### S2.5. Buckling Force of a Cylindrical Shell under Indentation

To estimate the buckling force, we treat the local force as a pressure acting over the part of the shell it deforms. Under uniform pressure *p*, the wall is compressed around the circumference by a force ∼ *pR* per unit length, and this compression is what makes the shell buckle. Consider again a buckle of length *L*, which we leave free for now. If the local force *F* is carried by the section that buckles, it compresses the wall around the circumference by ∼ *F/L* per unit length, the same as an average pressure ∼ *F/*(*RL*). We clarify, here *RL* is the area over which the shell spreads the force, not the area over which the load is applied. Consistent with this picture, a uniform pressure of order *p*_ring_ softens the shell against the dent-shaped deformation, because the dent has the form of a pressure buckle of length ∼ *ℓ* (Eq. S9). Using Eq. S9, the force needed to buckle a section of length *L* is then

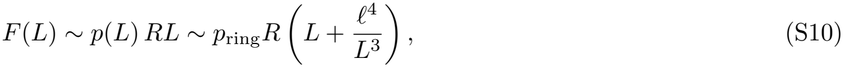

which is smallest for *L* ∼ *ℓ*. Under uniform pressure, a longer buckle is always easier, because its buckling pressure decreases with *L* towards *p*_ring_ (Eq. S9; Fig. S11b). Under a local force, however, the force must supply this pressure over the whole buckle. For buckles longer than ∼ *ℓ*, the required pressure hardly decreases further while the length keeps growing, so the required force increases with *L*. For buckles shorter than ∼ *ℓ*, stretching makes the pressure rise steeply, so the force increases again. The shell therefore prefers to buckle over the length of the dent, at

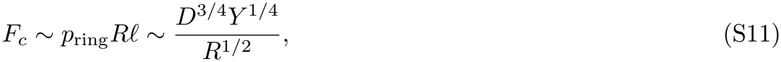

which is our estimate of the buckling force. Because the argument omits order-one factors, Eq. S11 gives the scale of the buckling force but not its prefactor. As a sanity check, we first compare Eq. S11 with the buckling force of bare microtubules measured in our AFM experiments. From here on, all numerical values discussed are based on the reference parameters listed in Table S3. These parameters are either measured in our experiments or taken from previous work. We explain how each is obtained below in the Reference Parameters section and test alternative choices in the Sensitivity Analysis section.

Bare microtubules buckle at 0.52 ± 0.10 nN (mean ± s.d.; Table S1). For a bare shell, Eqs. S11 and S6 together give *F*_*c*_ ∼ *kR*, so the buckling force can be estimated from the measured indentation stiffness of bare microtubules alone. With *k* = 0.069 N m^*−*1^ and *R* = 11.25 nm (Fig. S15a; Table S3), this gives *F*_*c*_ ∼ 0.78 nN, a reasonable estimate for a scaling argument. Previous work has shown that treating the AFM tip, of radius ∼20 nm, as exerting a point load changes the indentation response by at most ∼10% for indentations up to a few nanometers [27], which is small compared with the order-one factors omitted here. We note that this agreement is partly expected: *F*_*c*_ ∼ *kR* corresponds to an indentation depth *δ*_*c*_ ∼ *R* at buckling, and a shell must buckle before it is flattened. The main use of the model, however, lies in how the buckling force depends on the stiffnesses of the wall, *F*_*c*_ ∝ *D*^3*/*4^*Y* ^1*/*4^ (Eq. S11), which we use next to estimate how a coating changes the buckling force. We compare coated and bare microtubules through the ratio of their buckling forces. Assuming that the coating changes only the stiffnesses of the wall, and not the way the shell buckles, the unknown prefactor is the same for coated and bare microtubules and cancels in this ratio.

##### S2.6. From Bare Shells to Coated Shells

The buckling force of a bare shell depends on its wall only through two quantities, the bending stiffness *D* and the stretching stiffness *Y*, with *F*_*c*_ ∼ *D*^3*/*4^*Y* ^1*/*4^*/R*^1*/*2^ (Eq. S11). A coating effectively modifies the wall, and with it these two stiffnesses, which we denote *D*_eff_ and *Y*_eff_ for the coated wall. To estimate by how much, we treat a small piece of the coated shell as a flat plate made of two layers, the wall and the coating, and calculate its bending and stretching stiffnesses. This is a standard calculation in the classical theory of layered (laminated) plates [51, 74]. We summarize it here for completeness. We first define the two stiffnesses for a single plate (Fig. S12a,b,c). We then calculate them for a plate made of two layers, either bonded to each other or free to slip (Fig. S12d,e). Finally, we apply the results to TPX2-coated microtubules (Figs. S13, S14, and S15) and estimate how the coating changes their buckling force (Fig. 4e; Table S4).

##### S2.7. Bending and Stretching Stiffness of a Plate

A plate is thin when its thickness is much smaller than its other dimensions and than its radius of curvature. We describe its deformation using the Kirchhoff–Love assumption: lines initially normal to the plate remain straight, remain normal to it, and do not change length as it deforms [74]. This neglects shear deformation through the thickness, which matters for thick, soft coatings (Assumptions and Limitations).

Consider a flat plate of thickness *t* (Fig. S12a). When the plate is bent with curvature *κ* in one direction only (Fig. S12b), material on the outside of the bend is stretched and material on the inside is compressed. For pure bending, somewhere in between lies a surface that keeps its original length, the neutral surface, at height *z* = *z*_*n*_. Because the normals stay straight and normal, the strain *ε* along the bend changes linearly with the height *z* through the thickness (Fig. S12c):

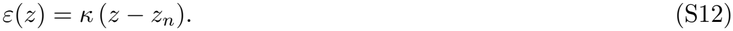

If the plate is also stretched as a whole, the strain becomes

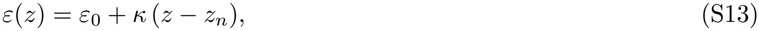

where *ε*_0_ is the strain of the neutral surface itself. The stress *σ* follows from Hooke’s law. In a thin plate, the stress normal to its surface is negligible (plane stress). For bending in a single direction, each strip of the plate is also held by its neighbors, so it cannot shrink or widen sideways (zero strain across the bend). With these two conditions, Hooke’s law for an isotropic material with Young’s modulus *E* and Poisson ratio *ν* gives the stress along the bend,

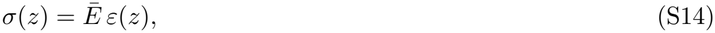

where *Ē* = *E/*(1 − *ν*^2^) is the plate modulus. It is larger than *E* because the sideways constraint stiffens the material. Adding up the stress through the thickness gives the two quantities that the plate transmits, its stress resultants. The in-plane stress resultant, *N* = ∫*σ dz*, is the force per unit width that the plate carries along the bend, a net pull or push. The moment resultant, or bending moment per unit width, *M* = ∫*σ* (*z* − *z*_*n*_) *dz*, is the torque per unit width that holds the plate bent (curved arrows in Fig. S12b). Because no net force acts in pure bending, the neutral surface lies at the stiffness-weighted middle of the plate, where ∫*Ē* (*z* − *z*_*n*_) *dz* = 0. Measured from this surface, stretching and bending decouple, and the stress resultants separate into a pure stretching part and a pure bending part,

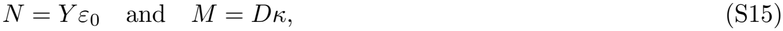

Where

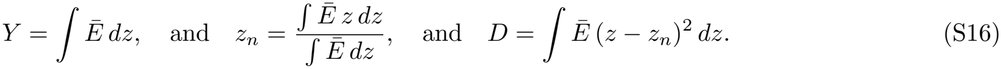

The stretching stiffness *Y* is the force per unit width needed to stretch the plate by a unit strain; it adds up the stiffness of the material through the thickness. The bending stiffness *D* is the moment per unit width needed to bend the plate to a unit curvature; it weights each piece of material by the square of its distance from the neutral surface, because material far from it is both strained more and acts at a longer lever arm. The elastic energy per unit area of the plate is 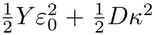. These are the stretching and bending energies used in the scaling estimates for the bare shell (Eq. S2), which is why its results depend on the wall only through *D* and *Y*. For a single uniform plate, *z*_*n*_ = *t/*2, and Eq. S16 gives *Y* = *Ēt* and *D* = *Ēt*^3^*/*12, as in Eq. S1.

**Fig. S12.**
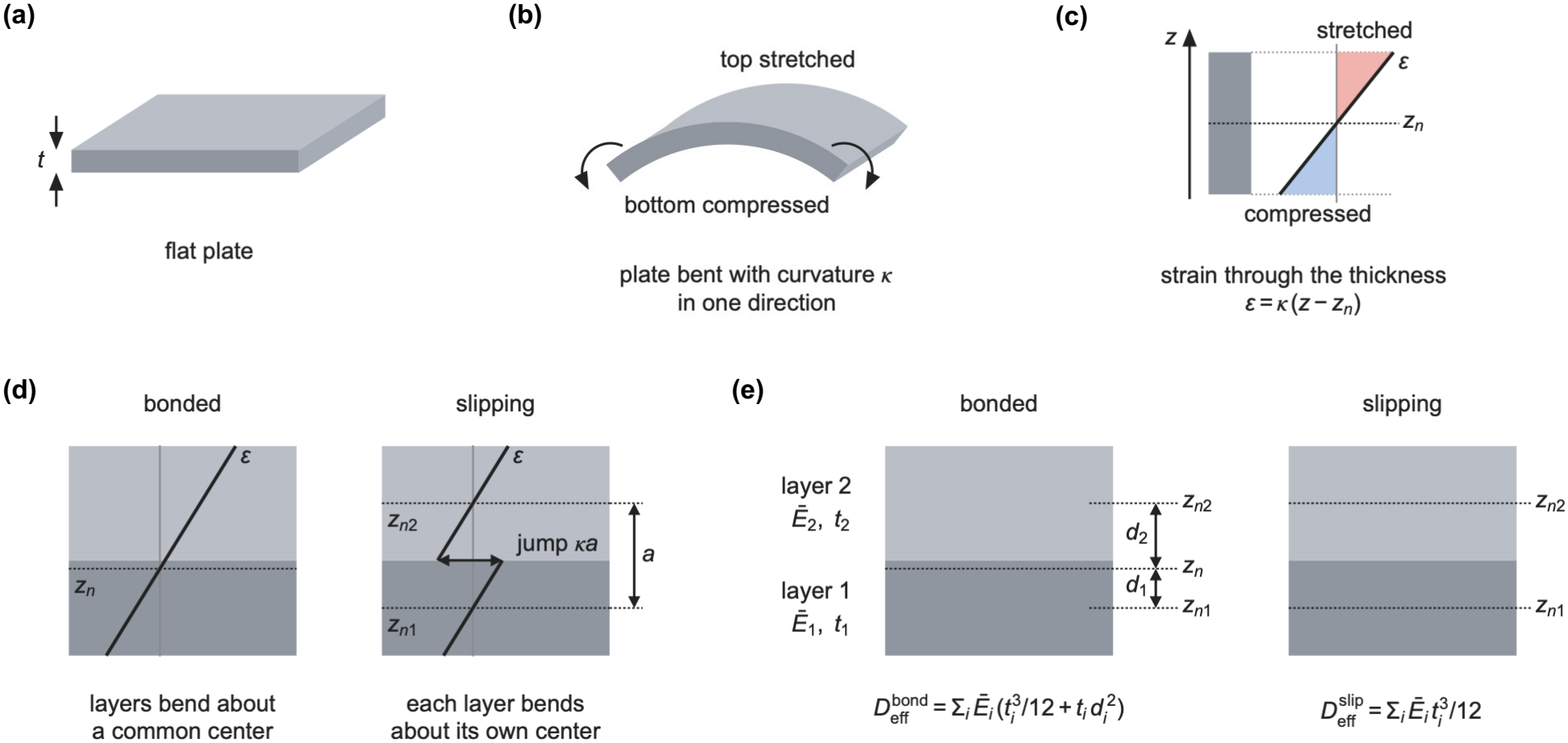
Bending of single-layer and two-layer plates. **(a)** A flat plate of thickness *t*. **(b)** The plate bent with curvature *κ* in one direction and kept straight in the other; curved arrows indicate the bending moments at its ends. Material on the outside of the bend (top) is stretched, and material on the inside (bottom) is compressed. **(c)** Strain along the bend through the thickness of the plate (left, a cut through the plate; right, the strain). Because lines normal to the plate stay straight and normal, the strain changes linearly through the thickness, *ε* = *κ* (*z* − *z*_*n*_), from compressed (blue) to stretched (red). The neutral surface *z*_*n*_ (dotted line) keeps its length. **(d)** Strain through the thickness of a plate made of two layers (layer 1, bottom, stiffer than layer 2, top), for the same curvature. Gray vertical line, zero strain. Left, bonded layers: the plate bends as one about its neutral surface *z*_*n*_ (dotted line), and the strain is a single straight line. Right, slipping layers: each layer bends about its own center, *z*_*n*1_ or *z*_*n*2_ (dotted lines), so the strain jumps by *κa* at the interface, where *a* (arrow) is the distance between the centers of the layers. **(e)** Bending stiffness of the two-layer plate, 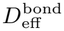 (left) and 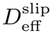 (right), with the formula for each case below its cartoon; *Ē*_*i*_ and *t*_*i*_, plate modulus and thickness of layer *i*. Left, bonded layers: the center of layer *i, z*_*ni*_, lies a distance *d*_*i*_ from the common neutral surface *z*_*n*_, the stiffness-weighted middle of the plate. Each layer resists bending through its own bending stiffness and, in addition, by being stretched or compressed as a whole at the lever arm *d*_*i*_ (Eq. S17). Right, slipping layers: each layer bends about its own center, so only the layers’ own bending stiffnesses add (Eq. S20). Thicknesses and deformations are exaggerated for visibility.

##### S2.8. Plates Made of Two Layers: Bonded and Slipping

We next analyze a plate composed of two layers. If the layers are bonded, the material is continuous across the interface, the Kirchhoff–Love assumption applies to the plate as a whole, and the strain is a single straight line through both layers (Fig. S12d, left). Eq. S16 then still holds, with *Ē* changing from layer to layer [51], and its integrals become sums over the layers (Fig. S12e, left). For layers with plate moduli *Ē*_*i*_ and thicknesses *t*_*i*_, whose centers *z*_*ni*_ lie a distance *d*_*i*_ = *z*_*ni*_ − *z*_*n*_ from the neutral surface, the stiffnesses of the plate are

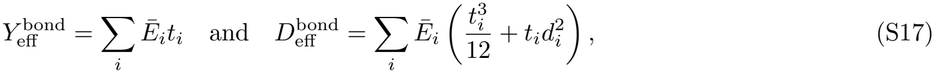

where the neutral surface lies at

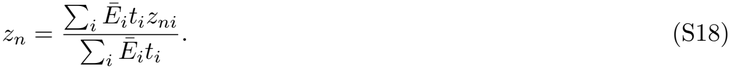

Each layer adds to the bending stiffness in two ways (Eq. S17). The first term is its own bending stiffness, as if it bent alone about its own center. The second is a lever-arm term: the layer as a whole is stretched or compressed by *κd*_*i*_ at a distance *d*_*i*_ from the neutral surface. This is the parallel-axis theorem. The lever-arm term grows with the square of the distance and can far exceed the layer’s own bending stiffness; this is why an I-beam, with most of its material in two flanges far from the neutral surface, is stiff in bending. A soft layer on a stiff one can therefore still raise the bending stiffness substantially, if it is thick. For two layers specifically, with stretching stiffnesses *Y*_*i*_ = *Ē*_*i*_*t*_*i*_, bending stiffnesses 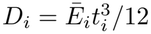, and centers a distance *a* = (*t*_1_ + *t*_2_)*/*2 apart, Eq. S17 gives

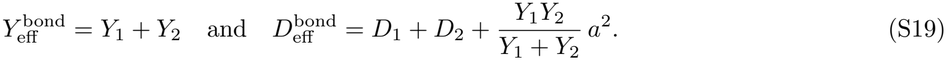

If instead the interfaces carry no shear, the layers can slide over each other while staying in contact, and the situation changes. They bend with the same curvature, but each about its own center, so the strain jumps at the interface (Fig. S12d, right). There is no common neutral surface and no lever-arm terms. Stretching all the layers equally gives them no reason to slip, so their stretching stiffnesses still add, as for bonded layers. We obtain

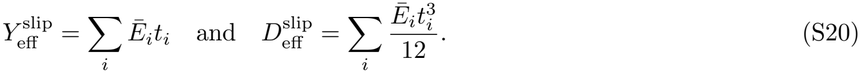

For two layers (Fig. S12e, right), the strain jumps by *κa* at the interface, and Eq. S20 gives

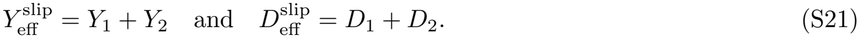

The stretching stiffness is therefore the same in both limits, 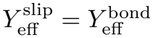, whereas the bending stiffness is not. Two identical sheets, for example, have 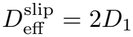 when slipping, but 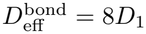 when bonded, the bending stiffness of a single sheet of twice the thickness. We note that an elastic slipping layer adds its own bending stiffness, because it must follow the curvature of the layer it rests on; in contrast, a liquid layer, which cannot sustain shear, adds nothing.

##### S2.9. The Coated Microtubule Wall

We now apply these results to the coated microtubule (Fig. S13a). Layer 1 is the microtubule wall, with effective thickness *t* and plate modulus *Ē*_MT_, and layer 2 is the TPX2 coating, with thickness *h* and plate modulus *Ē*_TPX2_; their centers are a distance *a* = (*t* + *h*)*/*2 apart (Fig. S13b). On its own, the wall has the stiffnesses of the bare shell, *Y* = *Ē*_MT_*t* and *D* = *Ē*_MT_*t*^3^*/*12. The main text shows that the TPX2 coating relaxes stress over ∼15 s (Fig. 4a), and that, below the buckling force, approach and retract curves on coated microtubules largely overlap (Fig. 4b; Fig. S8b), indicating an approximately elastic response at our fast loading timescale (*<*100 ms). We therefore model the coating as an elastic solid on timescales shorter than its relaxation time, including the loading times of our measurements (from *<*100 ms to ∼2 s; Fig. 4d). Since we do not know the coupling between the coating and the wall, we consider both limits: bonded and slipping.

We define two dimensionless quantities, the modulus ratio *m* = *Ē*_TPX2_*/Ē*_MT_ and the thickness ratio *n* = *h/t*. We then compute the effective bending and stretching stiffnesses of the coated wall relative to those of the bare wall (Eqs. S19 and S21), and the position of its neutral surface in the bonded limit (Eq. S18). For the bending stiffness, this gives

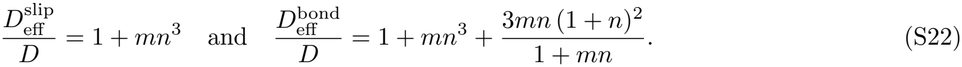

**Fig. S13.**
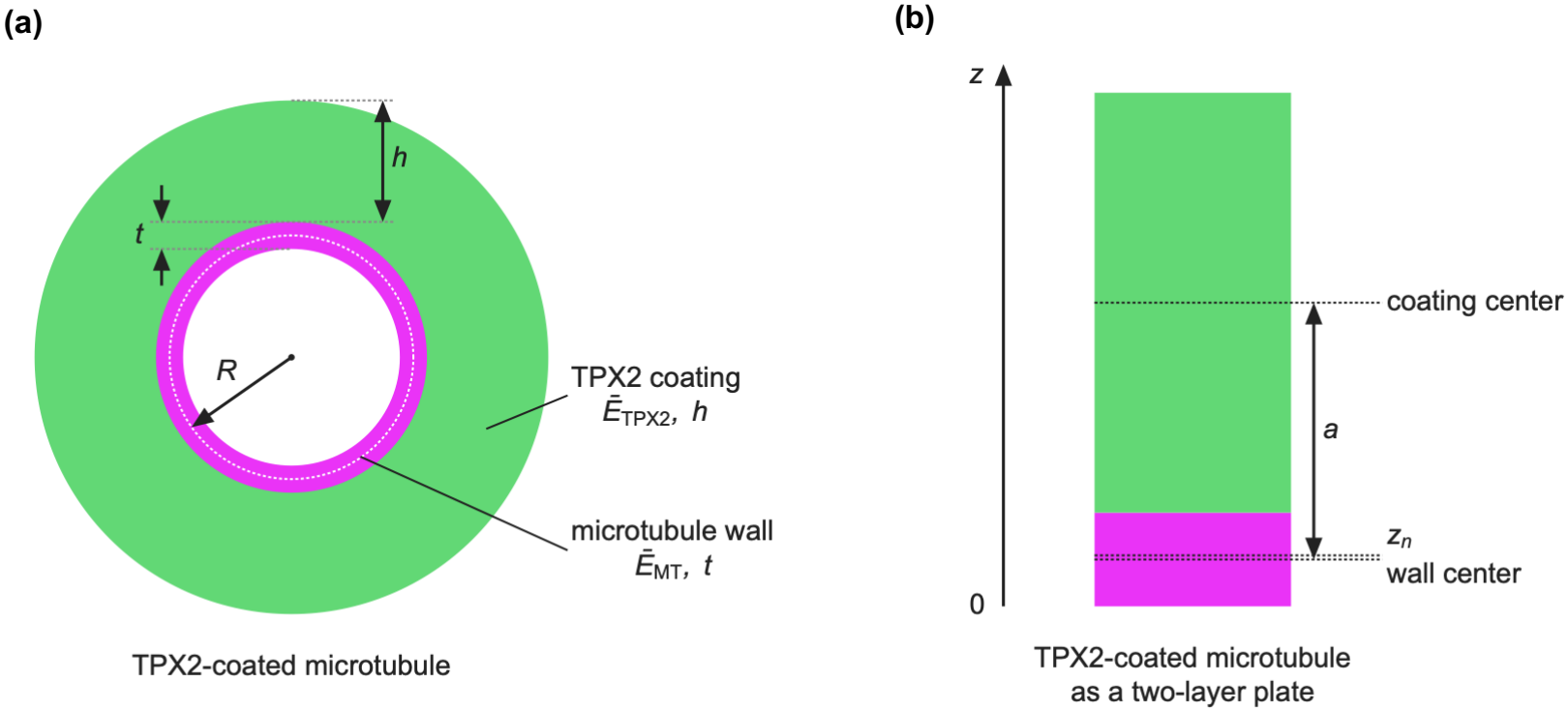
The coated microtubule wall. **(a)** Cross-section of a TPX2-coated microtubule, drawn to scale for the mean coating thickness at 650 nM TPX2 (*h* = 11.2 nm), with effective wall thickness *t* = 2.5 nm and microtubule outer radius *R*_*o*_ = 12.5 nm. Magenta, microtubule wall, with plate modulus *Ē*_MT_; green, TPX2 coating, with plate modulus *Ē*_TPX2_. White dotted circle, mid-surface of the microtubule wall, of radius *R* = 11.25 nm. **(b)** A small piece of the coated wall treated as a flat two-layer plate, drawn to scale through the thickness; *z* is measured from the inner surface of the microtubule wall. Dotted lines, centers of the coating and of the wall, a distance *a* = (*t* + *h*)*/*2 apart, and, for a bonded coating, the neutral surface *z*_*n*_. When bonded, the two layers bend as one about a single neutral surface, which lies at the average of the centers of the layers, weighted by their stretching stiffnesses (Eq. S24, evaluated with the reference moduli; Table S3, and measured coating thickness; Table S2). Because the coating’s stretching stiffness is small compared with the wall’s (*mn* ≈ 0.016 ≪ 1), *z*_*n*_ stays in the wall, only ∼0.1 nm above its center. When slipping, there is no common neutral surface: each layer simply bends about its own center (Fig. S12d).

For the stretching stiffness, which is the same in both limits, it gives

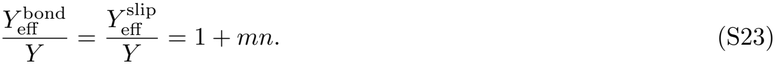

The bonded neutral surface lies at

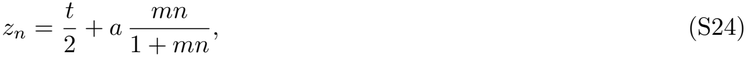

where *z* is measured from the inner surface of the wall, so that *t/*2 is its center (Fig. S13b). As a sanity check, a bonded coating of the same material and thickness as the wall (*m* = *n* = 1) gives 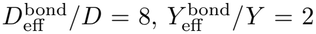 and *z*_*n*_ = *t*: the bending stiffness, stretching stiffness and mid-plane or neutral surface of a single wall of thickness 2*t*.

In general, these expressions show how a coating much softer than the wall (*m* ≪ 1) acts on it. Stretching adds up the stiffness of the layers through their thickness, so the coating contributes in proportion to *mn* (Eq. S23). The same quantity sets how far the bonded neutral surface moves from the center of the wall (Eq. S24). While *mn* ≪ 1, the stretching stiffness barely increases, and the wall bends about nearly its own center (exactly so in the slipping limit), with the coating lying entirely outside the neutral surface. Bending, in contrast, weights each piece of material by the square of its distance from the neutral surface (Eq. S22). The coating’s own bending stiffness grows as the cube of its thickness (*mn*^3^). When bonded, the coating also adds a lever-arm term, which grows as its stretching stiffness (*mn*) times the square of its distance from the neutral surface (since (1 + *n*)^2^ ∝ *a*^2^). Both terms grow much faster with *n* than *mn* does, so a soft coating can, if thick enough, stiffen the wall substantially in bending while barely changing its stretching stiffness or its neutral surface.

Fig. S14 maps Eqs. S22 and S23 over three orders of magnitude in *m* and two in *n*; because they depend only on *m* and *n*, the maps apply generally to an elastic coating on a thin wall. The stretching stiffness changes appreciably only where *mn* approaches 1, whereas the bending stiffness roughly doubles once *mn*^3^ ∼ 1, that is, once the coating is thicker than about *m*^*−*1*/*3^ times the wall, and earlier if bonded. For *m* = 0.01, a coating a hundred times softer than the wall, this requires a coating only about 2.5 (bonded) to 4.6 (slipping) times thicker than the wall, at which point the stretching stiffness has changed by at most ∼5%.

**Fig. S14.**
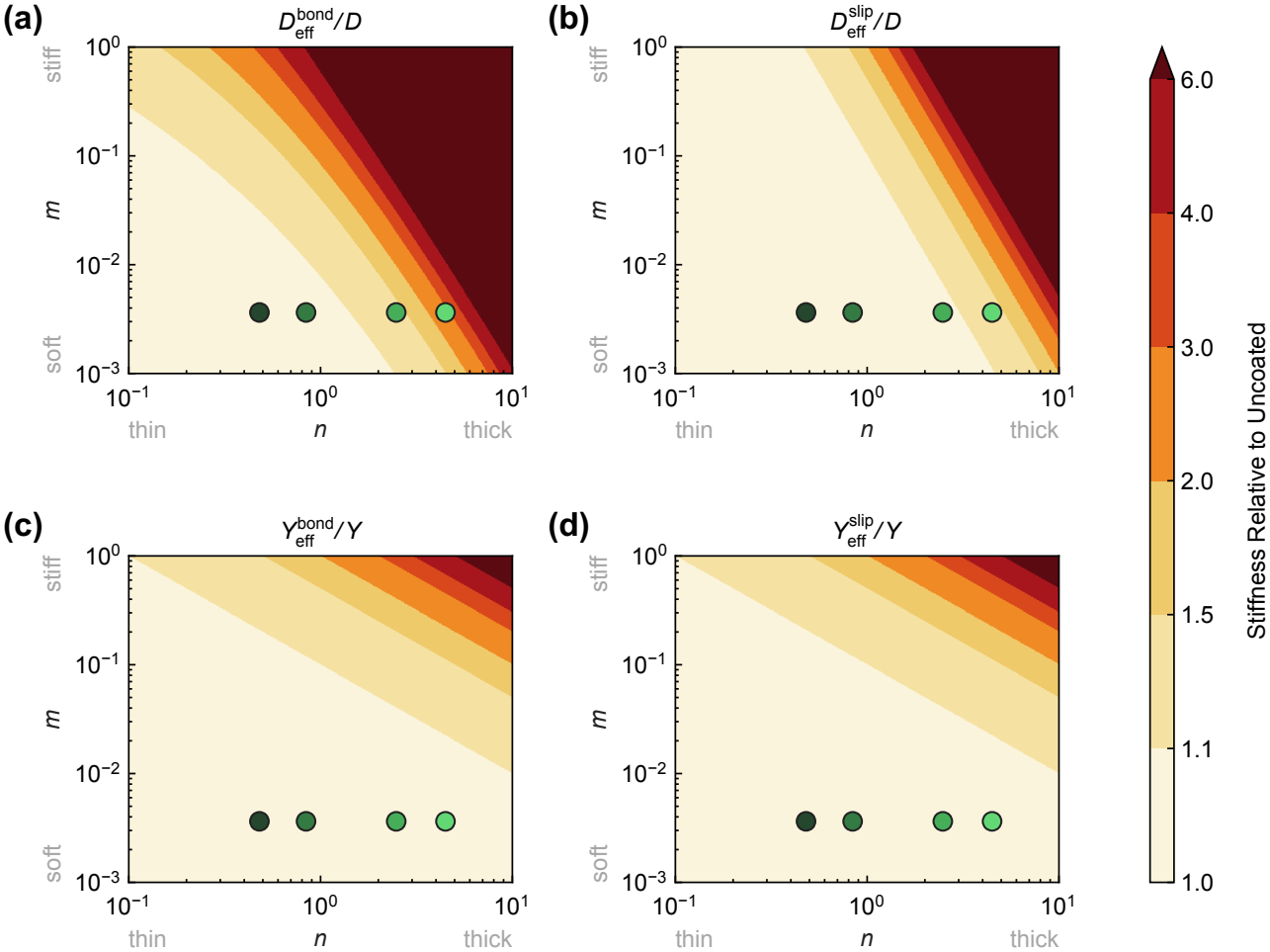
A soft but thick coating stiffens the wall in bending, but hardly in stretching. Stiffness of the coated wall relative to the uncoated wall, as a function of the thickness ratio *n* = *h/t* and the modulus ratio *m* = *Ē*_TPX2_*/Ē*_MT_ (Eqs. S22 and S23). One color scale for all panels; values above 6 are shown in the darkest color. **(a,b)** Bending stiffness with the coating bonded to the wall, 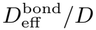 (a), or slipping, 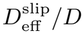(b). **(c,d)** Stretching stiffness for the same two cases, 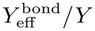 (c) and 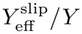 (d), which are identical (Eq. S23). Points, the values of *n* and *m* for the TPX2 coatings at 25, 100, 300 and 650 nM (dark to light green). Here, *n* = *h/t*, where *h* is the mean coating thickness at each concentration (Fig. 3b; Table S2) and *t* = 2.5 nm, and *m* ≈ 0.0036 is the ratio of the effective coating modulus, measured at 650 nM TPX2, to the wall modulus, calibrated on bare microtubules (Fig. S15; Table S3); we assume the same *m* at all concentrations. The maps show stiffness, not buckling force. The flat-plate treatment is expected to hold for *n* ≲ *R/t* ≈ 4.5; the 650 nM coating (*n* ≈ 4.5) is at this limit.

The thick TPX2 coatings at which we observe significant mechanical reinforcement (300 and 650 nM; Fig. 3c) approach this regime (two rightmost points in Fig. S14 in each panel). For these coatings, *m* ≈ 0.0036, the ratio of the effective coating modulus to the wall modulus (Fig. S15; Table S3; Reference Parameters), and *n* ≈ 2.5–4.5, from the measured mean coating thickness (Fig. 3b; Table S2; Table S4). For these values, the coating changes the stretching stiffness by less than 2% and moves the bonded neutral surface by only ∼0.1 nm (Fig. S13b). The bending stiffness, however, rises by factors of 1.06–1.33 if slipping and 1.38–2.76 if bonded. By contrast, the thin films at 25 and 100 nM are thinner than the wall (*n* ≈ 0.5 and 0.8; the two leftmost points in Fig. S14 in each panel) and raise the bending stiffness by at most ∼3%. This is the central point of our model: thickness can matter more than stiffness, so a coating a few hundred times softer than the wall can still stiffen it substantially in bending, provided it is thick.

##### S2.10. Buckling Force of Coated Microtubules

The scaling results for the bare shell (Eqs. S5, S6 and S11) depend on the wall mainly through its bending and stretching stiffnesses, *D* and *Y*. They also depend on the radius *R* of the shell, measured from the axis of the microtubule to the neutral surface of the wall about which it bends (for the bare wall this is its mid-surface). A coating can, in principle, effectively change all three quantities. For the TPX2 coatings in our experiment, however, *mn* ≪ 1 (Table S3; Table S2). Therefore, the coating raises *Y* by less than 2%, and moves the neutral surface outward by at most ∼0.1 nm, about 1% of *R*, in the bonded limit, and not at all in the slipping limit (Eq. S24); both changes are largest for the thickest coating (650 nM). Through Eq. S11, each of these changes the buckling force by less than 0.5%, the first raising it and the second lowering it, so we neglect both and keep *Y* and *R* at their bare values. We define the normalized buckling force 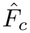 as the buckling force of a coated microtubule divided by that of a bare one.

Using Eq. S11 for both, and assuming, as above, that the coating changes the stiffness of the wall but not the way the shell buckles, the unknown prefactor cancels, giving

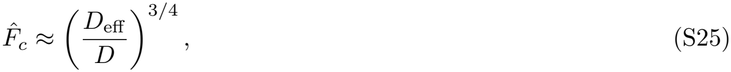

with *D*_eff_ between its slipping and bonded limits (Eq. S22). The buckling force therefore rises more slowly than the bending stiffness: doubling *D* gives 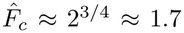, and doubling the buckling force 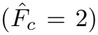 requires *D*_eff_ */D* ≈ 2^4*/*3^ ≈ 2.5. At 650 nM, for example, the bonded limit raises *D* by a factor of 2.76 but gives 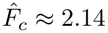.

We evaluate Eq. S25 with the reference parameters (Table S3) and the measured mean coating thickness (Table S2). None of them is fitted to the buckling forces: each is either measured independently or taken from previous work on microtubule mechanics, and we chose the fit windows and models on physical grounds before comparing the predictions with the measured normalized buckling force (Fig. 4e; Table S4). We next outline how the reference parameters are obtained.

##### S2.11. Reference Parameters

The reference parameters are listed in Table S3, with 95% confidence intervals, obtained by bootstrapping over microtubules (Methods), for the measured quantities and those derived from them. The mean coating thickness at each concentration is listed in Table S2 and Table S4. We now summarize how the reference parameters were obtained.

**Table S3.** Reference parameters. Values used for all numerical results outside the Sensitivity Analysis. The 95% confidence intervals are from bootstrapping over microtubules; those of *E*_MT_ and *Ē*_MT_ follow from that of *k*, and that of *m* from pairing the bootstrap resamples of bare and 650 nM microtubules. The mean coating thickness *h* at each concentration is listed in Table S4; sources are given in the text.

| Parameter | Value [95% CI] | Source |
|---|---|---|
| *R*<sub>*o*</sub> | 12.5 nm | microtubule outer radius (half the ∼25 nm diameter) |
| *t* | 2.5 nm | effective microtubule wall thickness |
| *R* | 11.25 nm | microtubule mid-surface radius (given by *R*<sub>*o*</sub> − *t*/2) |
| *k* | 0.069 [0.064, 0.075] N m<sup>−1</sup> | linear fit, 2–6 nm, bare microtubules (Fig. S15a) |
| *C* | 1 | close to the finite-element value 1.18 (tested in Sensitivity Analysis) |
| *ν*<sub>MT</sub> | 0.3 | as used in previous finite-element calculations |
| *E*<sub>MT</sub> | 264 [243, 286] MPa | *k* = *C* *E*<sub>MT</sub>*t*<sup>5/2</sup>/*R*<sup>3/2</sup> |
| *Ē*<sub>MT</sub> | 290 [267, 314] MPa | *E*<sub>MT</sub>/(1 − *ν*<sup>2</sup><sub>MT</sub>) |
| *R*<sub>tip</sub> | 20 nm | nominal AFM tip radius (Methods) |
| *Ē*<sub>TPX2</sub> | 1.06 [0.81, 1.30] MPa | Hertz fit, 0–3 nm, microtubules with 650 nM TPX2 (Fig. S15b) |
| *ν*<sub>TPX2</sub> | 0.5 | nearly incompressible |
| *E*<sub>TPX2</sub> | 0.79 MPa | *Ē*<sub>TPX2</sub>(1 − *ν*<sup>2</sup><sub>TPX2</sub>) |
| *m* | 0.0036 [0.0028, 0.0046] | *Ē*<sub>TPX2</sub>/*Ē*<sub>MT</sub> |

###### Microtubule

We take the outer radius of microtubules as *R*_*o*_ = 12.5 nm, half their well-established outer diameter of ∼25 nm [23, 44]. The mean height of bare microtubules in our AFM images is 24.1 nm, slightly below 25 nm, consistent with a small compression at the 75 pN contact threshold used to read heights (Methods). The microtubule wall is not uniform: its thickness varies between ∼1 nm at the inter-protofilament bridges and ∼4 nm at the protofilaments [27], so a uniform shell model requires an effective wall thickness. We use *t* = 2.5 nm, which is close to the average thickness of the wall and within the range used in previous shell models of microtubules [26]. The mid-surface radius is then *R* = *R*_*o*_ − *t/*2 = 11.25 nm. We obtain the modulus of the wall from the measured indentation stiffness of bare microtubules, *k* = 0.069 N m^*−*1^, from a linear fit over 2–6 nm of their averaged force–indentation curve (Fig. S15a). The shell model [26, 27] predicts a linear force–indentation response for small indentations (Eq. S6), so we choose this range to leave out the initial contact region and the approach to buckling, where the averaged curve shows small nonlinearities. This stiffness of our GMPCPP-stabilized microtubules is similar to that reported by Schaap et al. (0.074 N m^*−*1^ ± 17%, mean ± s.d.) [27] and below that of de Pablo et al. (0.100 N m^*−*1^ ± 5%) [26], both for taxol-stabilized microtubules. The scaling estimate for the indentation stiffness (Eq. S6) fixes how *k* depends on the wall but not its numerical prefactor, so we write *k* = *C E*_MT_*t*^5*/*2^*/R*^3*/*2^, in terms of *E*_MT_ rather than *Ē*_MT_, as in previous finite-element work, so that *C* also absorbs the factor 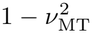. Finite-element calculations for AFM indentation of a microtubule lying on a flat surface give *C* = 1.18 in this form [26]; because this is close to unity, we take *C* = 1, and test *C* = 1.18 in the Sensitivity Analysis. We take *ν*_MT_ = 0.3, based on previous work [26]. This ultimately gives *E*_MT_ ≈ 264 MPa and *Ē*_MT_ ≈ 290 MPa. Because *E*_MT_ ∝ *t*^*−*5*/*2^ at fixed *k*, this is an effective modulus, tied to the assumed wall thickness; we explore alternative choices of the wall thickness in the Sensitivity Analysis.

###### TPX2 Coating

Measuring the modulus of the microtubule-bound TPX2 coating is challenging: the coating is soft, its thickness is comparable to the size of the tip contact, and it rests on a compliant shell. We therefore take a minimal approach and obtain an effective short-time modulus of the coating. We fit the initial portion of the averaged force–indentation curve at 650 nM TPX2 with the Hertz model [73] (Fig. S15b). The nominal AFM tip radius *R*_tip_ is 20 nm (Methods). We limit the fit window to the first 3 nm of the curve. Because the curves start at a ∼25 pN contact-detection threshold, and first contact is difficult to identify on soft samples, we leave the contact point, *δ*_0_, free in the fit. This is common practice for soft materials [71]. With the indentation *δ* measured from the threshold, the fit places first contact at *δ*_0_ ≈ −3.3 nm, that is, the tip has already indented the coating by ∼3.3 nm when the force reaches the threshold (Fig. S15b). We choose the fit range on physical grounds: it must extend to at least ∼2 nm to contain enough points to locate the contact point, and it ends at ∼3 nm, where the contact radius reaches the mean coating thickness. Up to this point the force stays below ∼100 pN, so the shell beneath takes only about 20% of the indentation (estimated from the bare-microtubule stiffness, *F/k*). The Hertz fit gives the plate modulus directly, *Ē*_TPX2_ ≈ 1.06 MPa, which corresponds to *E*_TPX2_ ≈ 0.79 MPa for *ν*_TPX2_ = 0.5, as for a nearly incompressible soft material. The Hertz model treats the coating as a uniform half-space, which requires the contact radius to be much smaller than the coating thickness [73]. Across our fit window, however, the contact radius, 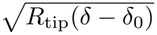, is ∼8–11 nm, comparable to the mean coating thickness at 650 nM (∼11 nm), so the fitted value should be taken as an estimate of an effective modulus of the coating on the microtubule. Correcting for the finite thickness of the coating, treated as a layer on a rigid support, would lower the fitted modulus, whereas correcting for the compliance of the shell beneath, taken to be as soft as a bare microtubule, would raise it. These two corrections assume opposite extremes for the support, so we do not apply them to the reference value. We test both, together with other fitting choices, in the Sensitivity Analysis. We assume that the modulus of the coating is the same at all TPX2 concentrations. Together, these give *m* = *Ē*_TPX2_*/Ē*_MT_ ≈ 0.0036.

**Fig. S15.**
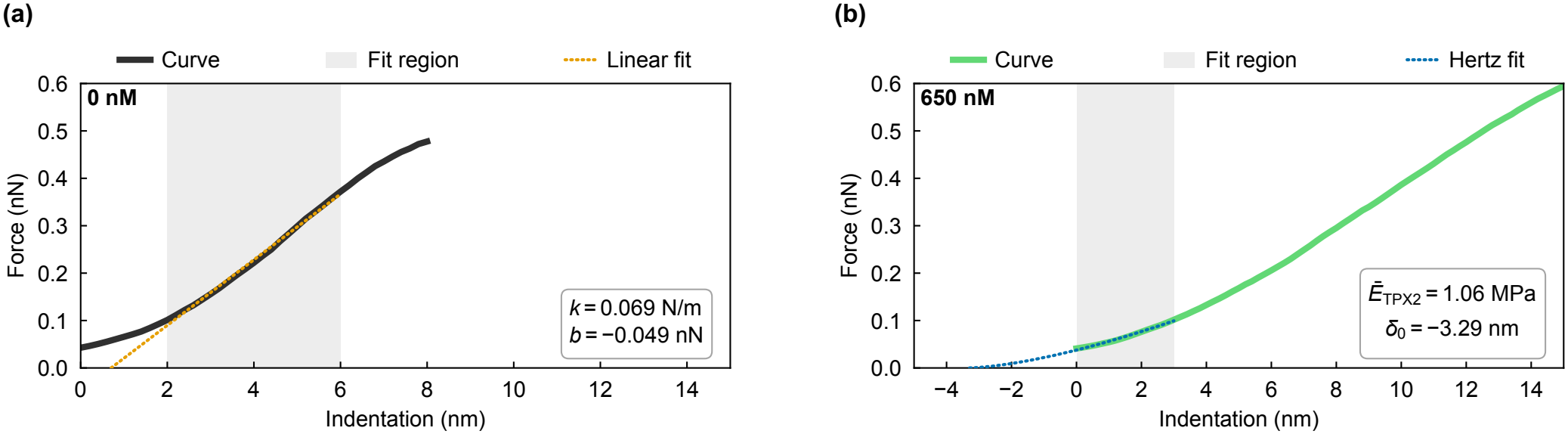
Reference fits for the microtubule wall stiffness and the coating modulus. Indentation *δ* is measured from the ∼25 pN contact-detection threshold. **(a)** Averaged force–indentation curve of bare microtubules (0 nM; 92 curves from 37 microtubules), shown up to 8 nm. A linear fit, *F* = *kδ* + *b*, over 2–6 nm (shaded) gives *k* = 0.069 N m^*−*1^ and *b* = −0.049 nN. The fit window leaves out the initial contact region and the approach to buckling, where the averaged curve shows small nonlinearities. **(b)** Averaged force–indentation curve of microtubules coated with 650 nM TPX2 (197 curves from 56 microtubules), shown up to 15 nm. A Hertz fit, 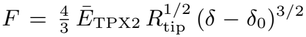, with *R*_tip_ = 20 nm, zero baseline and a free contact point *δ*_0_, over 0–3 nm (shaded), gives an effective plate modulus *Ē*_TPX2_ = 1.06 MPa and *δ*_0_ = −3.29 nm. Here 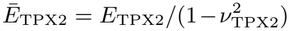. Values with 95% confidence intervals are listed in Table S3. Averaged curves at all concentrations are shown in Fig. 3e and Fig. S6b.

###### TPX2 Coating Thickness

For *h*, we use the mean coating thickness measured at each TPX2 concentration. This is the mean height of coated microtubules minus that of bare microtubules in AFM images (Fig. 3b; Table S2; values with 95% confidence intervals in Table S4). Using the mean is a simplification: the local thickness varies widely along and between microtubules, and the measured heights are lower bounds because the coating is already compressed when heights are read, as we discuss below and in Assumptions and Limitations.

###### Consistency with AFM Imaging

That the coating appears in our AFM images with a mean thickness of ∼11 nm (650 nM) gives an order-of-magnitude check of the coating modulus that is independent of the force curves. Because each tip contact during imaging is much shorter than the relaxation time of the coating (∼15 s), the coating responds approximately elastically. Treating it as a Hertzian half-space, as above, a tip of radius *R*_tip_ = 20 nm indents it, at the contact threshold *F* = 75 pN used to read heights, by 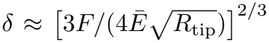. For the tip not to push through a coating ∼11 nm thick, this requires *Ē* ≳ 0.3 MPa. A coating as soft as bulk condensates (∼Pa to tens of kPa) would be indented almost entirely and would barely appear in the images. The coatings we image therefore require a short-time modulus of at least a few tenths of a megapascal, consistent with the Hertz fit to the force curves.

###### Estimate of Coating Compression

The tip also compresses the coating before the height is read, so the measured heights are lower bounds. To estimate by how much, we read the indentation at the 75 pN contact threshold from the averaged force–indentation curves, counted from first contact (zero force), not from the ∼25 pN threshold. For coated microtubules (650 nM), the averaged curve reaches 75 pN ∼2 nm past the threshold, and the Hertz fit places first contact ∼3.3 nm before it (*δ*_0_), so the indentation at 75 pN is ∼5 nm. For bare microtubules, the averaged curve reaches 75 pN ∼1.3 nm past the threshold. At the threshold it is already at ∼43 pN rather than 25 pN, because each curve is aligned where its force first stays above the threshold; extrapolating linearly with the measured stiffness *k* from zero force to this value adds ∼0.6 nm, giving ∼2 nm (compared with 75 pN*/k* ≈ 1.1 nm). Because the coating thickness is the difference between the coated and bare heights, it is underestimated by about the difference, ∼3 nm at 650 nM (Sensitivity Analysis). Since both contact points are extrapolated from fits, this is a rough estimate.

##### S2.12. Comparison with Measured Buckling Forces

We now compare the normalized buckling forces predicted using the reference parameters (Eq. S25) with the measured values (Fig. 4e; Table S4). The measured 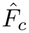 is the mean buckling force at each concentration divided by the mean for bare microtubules, plotted against the mean coating thickness *h*. Its error bars are 95% confidence intervals from bootstrapping over microtubules (Methods). Bare microtubules define 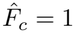 and are plotted at *h* = 0 without error bars. The two curves are the slipping and bonded predictions (Eqs. S22 and S25) as a function of *h*, with *n* = *h/t*. Their bands, 95% confidence intervals from bootstrapping over microtubules (Methods), reflect only the statistical uncertainty of the two moduli, through *m*.

For the reference parameters, the measured values of 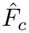 at 300 and 650 nM lie well above the slipping prediction and close to the bonded one: at 650 nM within its 95% band, and at 300 nM just above it, with overlapping confidence intervals. For the thin films (25 and 100 nM), both predictions and the measurements are close to 1. The reinforcement at 300 and 650 nM thus exceeds that of a freely slipping coating, consistent with a coating that is coupled to the wall. These predictions rest on the reference parameters and several simplifications. The Sensitivity Analysis examines how the uncertainty in the measured quantities and the choice of parameters and fits change the predictions: at 300 and 650 nM, the measured values exceed the slipping prediction for every choice we test, whereas how close they lie to the bonded prediction depends largely on the coating modulus and thickness. The model also neglects effects that act in opposite directions: variation of the local coating thickness, its compression during imaging and the larger effective contact area under the tip would make the measured reinforcement exceed the prediction, whereas shear across a thick, soft bonded coating and the curvature of thick coatings would make the bonded prediction too high (Assumptions and Limitations). We therefore compare the model with the data only at the level of the magnitude of the reinforcement and its trend with coating thickness.

##### S2.13. Sensitivity Analysis

The reference parameters carry uncertainties and involve choices: the wall thickness, the radius, the prefactor used to calibrate the wall modulus, the Poisson ratio of the wall, the fits that give both moduli, the nominal tip radius, and the coating thickness. Because 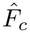 depends only on *m* and *n* (Eqs. S22 and S25), each of these parameters acts through one or both of them. To test how the predicted values of 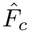 depend on these choices and uncertainties, we recalculate 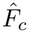 while changing one parameter or fitting choice at a time from the reference set, without stacking changes (Table S5). Rows that use an end of a 95% confidence interval show the effect of the statistical uncertainty of that input alone. Unlike in the rest of this *SI Appendix*, the numbers below refer specifically to these parameter variations rather than to the reference set. We mostly quote and discuss the bonded prediction at 650 nM, because the thickest coating responds most strongly to every variation (the coating’s contribution to the bending stiffness grows roughly as *n*^3^) and also has the largest difference between the slipping and bonded predictions. The changes at 300 nM are smaller, and those for the thin films (25 and 100 nM) are almost negligible. All values are listed in Table S5.

**Table S4.**
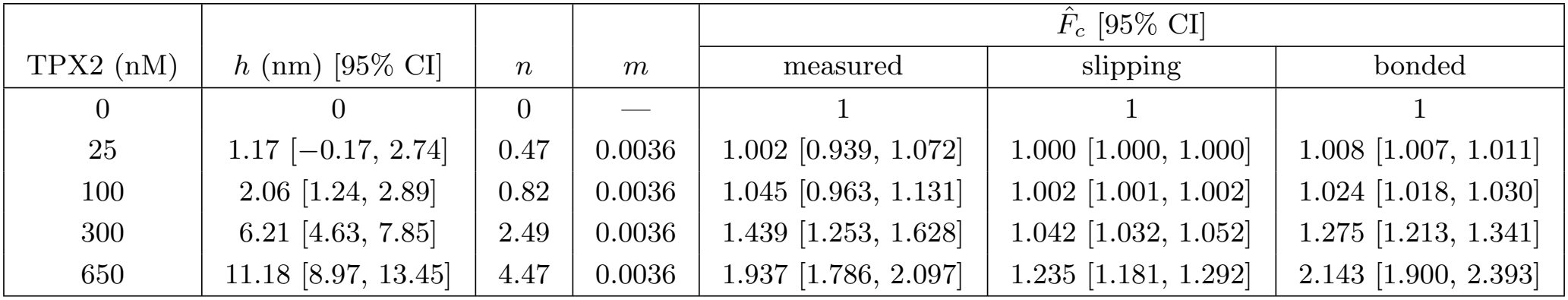
Measured and predicted normalized buckling forces. Bare microtubules (0 nM) define *h* = 0 and 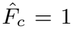. Mean coating thickness, *h*, with 95% confidence interval from a bootstrap over microtubules (the lower end at 25 nM is below zero); *n* = *h/t*. Ratio of the effective coating modulus to the wall modulus, *m* = *Ē*_TPX2_*/Ē*_MT_, assumed the same at all concentrations (95% confidence interval 0.0028–0.0046; Table S3; Methods). Measured 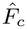, mean buckling force divided by the mean for bare microtubules, with 95% confidence interval from a bootstrap over microtubules (Methods). Slipping and bonded, predictions of Eqs. S22 and S25 with the reference parameters (Table S3); their 95% confidence intervals reflect only the statistical uncertainty of the two moduli, through *m*. Measured and predicted values are compared in Fig. 4e.

|  |  |  |  | *F̂<sub>c</sub>* [95% CI] |  |  |
| TPX2 (nM) | *h* (nm) [95% CI] | *n* | *m* | measured | slipping | bonded |
|---|---|---|---|---|---|---|
| 0 | 0 | 0 | — | 1 | 1 | 1 |
| 25 | 1.17 [−0.17, 2.74] | 0.47 | 0.0036 | 1.002 [0.939, 1.072] | 1.000 [1.000, 1.000] | 1.008 [1.007, 1.011] |
| 100 | 2.06 [1.24, 2.89] | 0.82 | 0.0036 | 1.045 [0.963, 1.131] | 1.002 [1.001, 1.002] | 1.024 [1.018, 1.030] |
| 300 | 6.21 [4.63, 7.85] | 2.49 | 0.0036 | 1.439 [1.253, 1.628] | 1.042 [1.032, 1.052] | 1.275 [1.213, 1.341] |
| 650 | 11.18 [8.97, 13.45] | 4.47 | 0.0036 | 1.937 [1.786, 2.097] | 1.235 [1.181, 1.292] | 2.143 [1.900, 2.393] |

###### Wall

The wall parameters act mainly through the effective wall modulus *Ē*_MT_, which we recalibrate from the measured indentation stiffness of bare microtubules in every row, so that *k* = *C E*_MT_*t*^5*/*2^*/R*^3*/*2^ stays fixed. A change in *Ē*_MT_ changes *m* = *Ē*_TPX2_*/Ē*_MT_, and with it the predicted 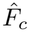: a stiffer wall gives a smaller *m* and a lower prediction.

Using the ends of the 95% confidence interval of *k*, or *k* from a linear fit over 0–8 nm (instead of 2–6 nm), changes the bonded prediction at 650 nM only modestly, to 2.07–2.28 (reference 2.14). Using the finite-element prefactor *C* = 1.18 from previous work [26], the outer radius instead of the mid-surface radius (*R* = *R*_*o*_), or a different Poisson ratio, *ν*_MT_ = 0.2 or 0.5, gives 1.96–2.32. Each of these changes the prediction by at most ∼8%. The wall-thickness rows span the wall from the inter-protofilament bridges (*t* = 1 nm) to the protofilaments (*t* = 4 nm) [27], and include the effective thickness of ∼1.6 nm used in previous finite-element models [26, 27]. Unlike the other wall parameters, *t* changes not only *m* but also *n* = *h/t*. The two effects largely cancel because the coating term *mn*^3^ ∝ *t*^5*/*2^*/t*^3^ = *t*^*−*1*/*2^. Over *t* = 1–4 nm, *Ē*_MT_ changes about 39-fold, yet the bonded prediction at 650 nM stays within 2.14–2.35, because the wall modulus is calibrated from the measured *k*. At 1.6 nm, our wall modulus is *E*_MT_ ≈ 0.86 GPa, comparable to the 0.6–0.8 GPa found at similar thicknesses in previous work [26, 27]. We use 2.5 nm as the reference because it is close to the radially averaged wall [26]; the prediction hardly depends on this choice. At *t* = 4 nm, *t/R* ≈ 0.38, outside the thin-shell regime (*t/R* ≈ 0.22 for the reference), so this row tests how much the assumed thickness matters, not the validity of the model there. Across all wall rows, the bonded prediction ranges from 1.96 to 2.35 at 650 nM (reference 2.14) and from 1.23 to 1.32 at 300 nM (reference 1.28), within ∼10% and ∼4% of the reference values. Finite-element models have predicted that MAPs binding in the grooves between protofilaments could stiffen the shell under indentation [26, 27, 35]. The effect is pronounced when the added material is as stiff as the wall [35], but we expect it to be small for a material as soft as the TPX2 coating, because the bending stiffness a layer adds scales with its modulus (Eq. S22).

###### Coating modulus

The coating-modulus rows change only *Ē*_TPX2_, and therefore only *m*. Both *Ē*_MT_ and *h* stay at their reference values. Because the Hertz fit gives *Ē*_TPX2_ directly, the Poisson ratio of the coating does not enter. Using the ends of the 95% confidence interval of *Ē*_TPX2_ gives 0.81 MPa and 1.30 MPa (reference: 1.06 MPa) and moves the bonded prediction at 650 nM to 1.90 and 2.37 (reference: 2.14), a change of about 11%. Changing the Hertz fit window to 0–2 nm or 0–4 nm (instead of 0–3 nm) gives *Ē*_TPX2_ = 0.90 MPa or 1.18 MPa, and a bonded prediction of 1.99 or 2.26, a change of no more than 7%. A Hertz fit with a fixed contact point and a free force offset nearly doubles *Ē*_TPX2_ (1.93 MPa) and raises the bonded prediction to 2.93, about 37% higher than the reference. However, it implies a non-zero force at first contact, which is not physical. The next three rows correct the Hertz model for the support beneath the coating. They assume opposite extremes for the support, and hence bracket the reference value from opposite sides. The thin-layer correction of Dimitriadis et al. [77, 78] treats the coating as a layer of finite thickness on a rigid support, either bonded or non-bonded. This gives *Ē*_TPX2_ ≈ 0.13–0.20 MPa, lowering the bonded prediction at 650 nM to 1.16–1.24, a decrease of 42–46%, and below the measured value (1.94). This correction gives a lower bound: it overcorrects for the finite thickness of the coating, because the shell underneath is in fact compliant. Treating the coating and the shell as springs in series, with the shell as soft as a bare microtubule, gives an upper bound, *Ē*_TPX2_ ≈ 1.8 MPa, and raises the bonded prediction at 650 nM to 2.81, an increase of 31%. Finally, a nominal tip radius of 15 nm or 25 nm (instead of 20 nm) scales *Ē*_TPX2_ by (20 nm*/R*_tip_)^1*/*2^, to 1.22 or 0.95 MPa, and gives a bonded prediction of 2.30 or 2.04, a change of at most 7%. Across all coating-modulus rows, *Ē*_TPX2_ ranges from 0.13 to 1.93 MPa, depending on the assumptions, and the bonded prediction from 1.16 to 2.93 at 650 nM (−46% to +37%) and from 1.04 to 1.49 at 300 nM (−19% to +16%; reference 1.28). We do not stack these different corrections; for the reference, we use the simplest estimate, because the model aims at agreement in the magnitude of the reinforcement rather than at a precise prediction. Condensates can also be internally heterogeneous at the nanoscale, with local differences in molecular mobility and aging [79], so a single coating modulus is itself a simplification. The coating modulus therefore remains the largest source of uncertainty, which we discuss in Assumptions and Limitations.

**Table S5.**
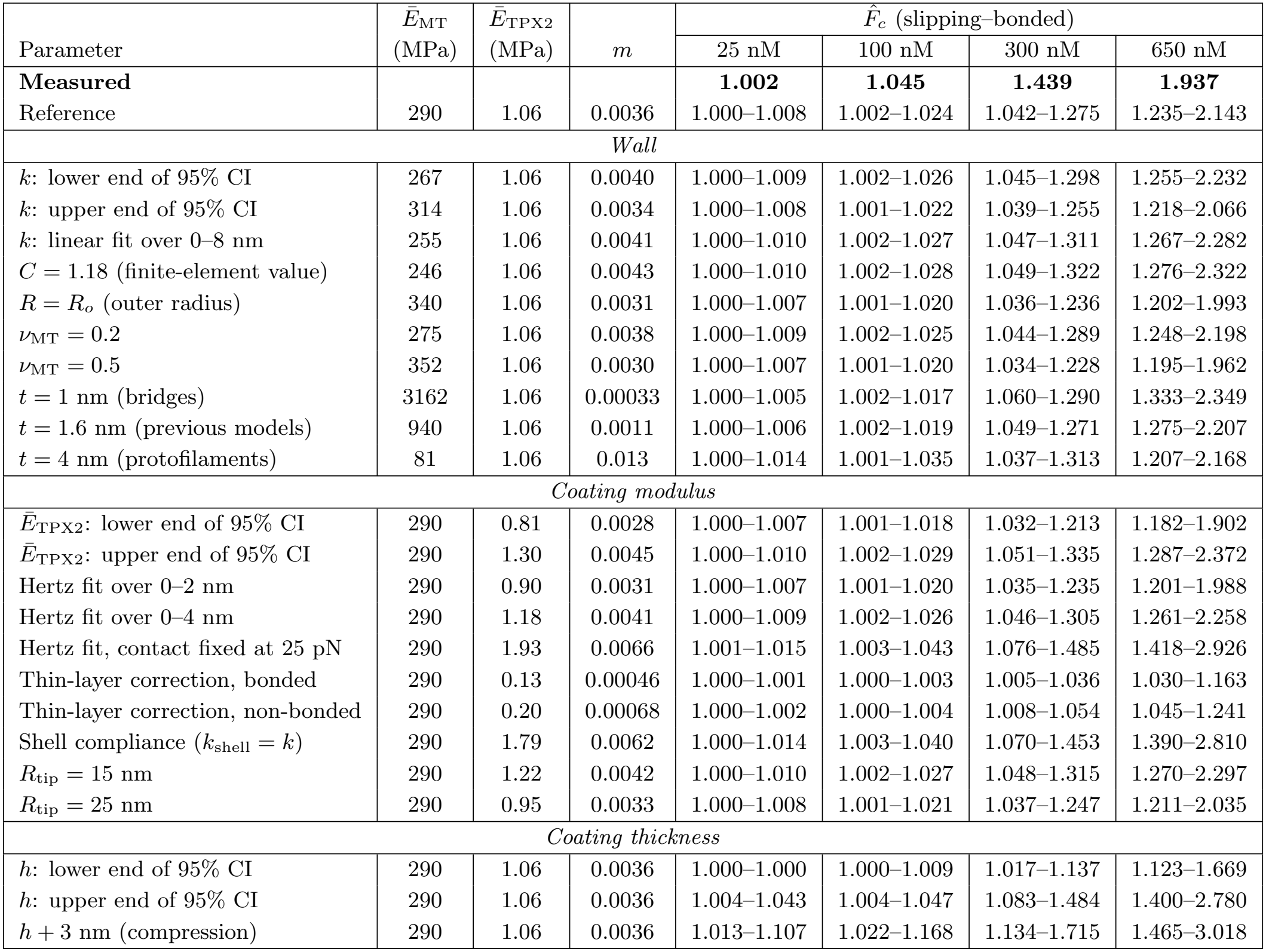
Sensitivity of the predicted normalized buckling force to the parameters and fitting choices. Each row changes one parameter or fitting choice from the reference set (Table S3); changes are not combined. Each cell gives the slipping and bonded predictions; the measured values and their 95% confidence intervals are in Table S4. *Wall rows: Ē*_MT_ is recalibrated from *k* in every row, with *C* kept at 1 where *ν*_MT_ changes. Changing *t* also changes the mid-surface radius *R* and *n* = *h/t*; *t/R* ≈0.08, 0.14 and 0.38 at *t* = 1, 1.6 and 4 nm (0.22 for the reference), so *t* = 4 nm lies outside the thin-shell regime. *Coating-modulus rows:* all come from the averaged force–indentation curve at 650 nM (Fig. S15b). The rows at the ends of the 95% confidence interval of *Ē*_TPX2_ change only *Ē*_TPX2_, so their *m* differs slightly from the confidence interval of *m* in Table S3, which also includes the uncertainty of *Ē*_MT_. The thin-layer corrections [77, 78] assume a rigid support and give lower bounds on *Ē*_TPX2_; the shell-compliance row assumes a shell as soft as a bare microtubule and gives an upper bound. The Hertz fit determines only the product 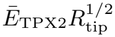, so the tip-radius rows rescale *Ē*_TPX2_ by (20 nm*/R*_tip_)^1/2^ and leave the fitted contact point unchanged. *Coating-thickness rows:* the lower end of the 95% confidence interval of *h* at 25 nM is set to zero. The compression row adds 3 nm to *h* at every concentration: a rough estimate of the coating compression at 650 nM (Reference Parameters), assumed to be the same at all concentrations. At 650 nM, the reference set (*n* ≈4.5) lies at the edge of the flat-plate limit (*n* ≲ *R/t* ≈4.5), and the compression row (*n* ≈5.7) goes beyond it.

|  | *Ē*<sub>MT</sub> | *Ē*<sub>TPX2</sub> |  | *F̂*<sub>*c*</sub> (slipping–bonded) |  |  |  |
| Parameter | (MPa) | (MPa) | *m* | 25 nM | 100 nM | 300 nM | 650 nM |
|---|---|---|---|---|---|---|---|
| **Measured** |  |  |  | **1.002** | **1.045** | **1.439** | **1.937** |
| Reference | 290 | 1.06 | 0.0036 | 1.000–1.008 | 1.002–1.024 | 1.042–1.275 | 1.235–2.143 |
| *Wall* |  |  |  |  |  |  |  |
| *k*: lower end of 95% CI | 267 | 1.06 | 0.0040 | 1.000–1.009 | 1.002–1.026 | 1.045–1.298 | 1.255–2.232 |
| *k*: upper end of 95% CI | 314 | 1.06 | 0.0034 | 1.000–1.008 | 1.001–1.022 | 1.039–1.255 | 1.218–2.066 |
| *k*: linear fit over 0–8 nm | 255 | 1.06 | 0.0041 | 1.000–1.010 | 1.002–1.027 | 1.047–1.311 | 1.267–2.282 |
| *C* = 1.18 (finite-element value) | 246 | 1.06 | 0.0043 | 1.000–1.010 | 1.002–1.028 | 1.049–1.322 | 1.276–2.322 |
| *R* = *R*<sub>*o*</sub> (outer radius) | 340 | 1.06 | 0.0031 | 1.000–1.007 | 1.001–1.020 | 1.036–1.236 | 1.202–1.993 |
| *ν*<sub>MT</sub> = 0.2 | 275 | 1.06 | 0.0038 | 1.000–1.009 | 1.002–1.025 | 1.044–1.289 | 1.248–2.198 |
| *ν*<sub>MT</sub> = 0.5 | 352 | 1.06 | 0.0030 | 1.000–1.007 | 1.001–1.020 | 1.034–1.228 | 1.195–1.962 |
| *t* = 1 nm (bridges) | 3162 | 1.06 | 0.00033 | 1.000–1.005 | 1.002–1.017 | 1.060–1.290 | 1.333–2.349 |
| *t* = 1.6 nm (previous models) | 940 | 1.06 | 0.0011 | 1.000–1.006 | 1.002–1.019 | 1.049–1.271 | 1.275–2.207 |
| *t* = 4 nm (protofilaments) | 81 | 1.06 | 0.013 | 1.000–1.014 | 1.001–1.035 | 1.037–1.313 | 1.207–2.168 |
| *Coating modulus* |  |  |  |  |  |  |  |
| *Ē*<sub>TPX2</sub>: lower end of 95% CI | 290 | 0.81 | 0.0028 | 1.000–1.007 | 1.001–1.018 | 1.032–1.213 | 1.182–1.902 |
| *Ē*<sub>TPX2</sub>: upper end of 95% CI | 290 | 1.30 | 0.0045 | 1.000–1.010 | 1.002–1.029 | 1.051–1.335 | 1.287–2.372 |
| Hertz fit over 0–2 nm | 290 | 0.90 | 0.0031 | 1.000–1.007 | 1.001–1.020 | 1.035–1.235 | 1.201–1.988 |
| Hertz fit over 0–4 nm | 290 | 1.18 | 0.0041 | 1.000–1.009 | 1.002–1.026 | 1.046–1.305 | 1.261–2.258 |
| Hertz fit, contact fixed at 25 pN | 290 | 1.93 | 0.0066 | 1.001–1.015 | 1.003–1.043 | 1.076–1.485 | 1.418–2.926 |
| Thin-layer correction, bonded | 290 | 0.13 | 0.00046 | 1.000–1.001 | 1.000–1.003 | 1.005–1.036 | 1.030–1.163 |
| Thin-layer correction, non-bonded | 290 | 0.20 | 0.00068 | 1.000–1.002 | 1.000–1.004 | 1.008–1.054 | 1.045–1.241 |
| Shell compliance (*k*<sub>shell</sub> = *k*) | 290 | 1.79 | 0.0062 | 1.000–1.014 | 1.003–1.040 | 1.070–1.453 | 1.390–2.810 |
| *R*<sub>tip</sub> = 15 nm | 290 | 1.22 | 0.0042 | 1.000–1.010 | 1.002–1.027 | 1.048–1.315 | 1.270–2.297 |
| *R*<sub>tip</sub> = 25 nm | 290 | 0.95 | 0.0033 | 1.000–1.008 | 1.001–1.021 | 1.037–1.247 | 1.211–2.035 |
| *Coating thickness* |  |  |  |  |  |  |  |
| *h*: lower end of 95% CI | 290 | 1.06 | 0.0036 | 1.000–1.000 | 1.000–1.009 | 1.017–1.137 | 1.123–1.669 |
| *h*: upper end of 95% CI | 290 | 1.06 | 0.0036 | 1.004–1.043 | 1.004–1.047 | 1.083–1.484 | 1.400–2.780 |
| *h* + 3 nm (compression) | 290 | 1.06 | 0.0036 | 1.013–1.107 | 1.022–1.168 | 1.134–1.715 | 1.465–3.018 |

###### Coating thickness

The coating-thickness rows change only *h*, and therefore only *n*. Both moduli, and hence *m*, stay at their reference values. Because the coating’s contribution to the bending stiffness grows roughly as *n*^3^, 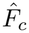 rises steeply with *h*, and these rows have a large effect. Using the ends of the 95% confidence interval of *h* moves the bonded prediction at 650 nM to 1.67 and 2.78, a change of −22% and +30%. We note that the measured heights are also lower bounds, because the coating is compressed when heights are read, by roughly 3 nm at 650 nM, as we estimated in the Reference Parameters section. The last row therefore adds 3 nm to *h* at every concentration, assuming the same compression everywhere. This raises the bonded prediction at 650 nM to 3.02 (+41%), although the slipping prediction stays below the measured value. At 650 nM, this row gives *n* ≈ 5.7, beyond the flat-plate limit (*n* ≲ *R/t* ≈ 4.5). For the thin films, a uniform 3 nm likely overstates the compression, because a film of 1–2 nm resting on the stiff wall should compress much less, so this row slightly overpredicts their reinforcement. Overall, across all coating-thickness rows, the bonded prediction ranges from 1.67 to 3.02 at 650 nM (−22% to +41%) and from 1.14 to 1.72 at 300 nM (−11% to +35%). The coating thickness is thus the second-largest source of uncertainty, and compression of the coating during imaging acts to raise the predictions (Assumptions and Limitations).

###### Neglected terms

In every row, the changes in the stretching stiffness and in the position of the bonded neutral surface that we neglect in Eq. S25 each change the buckling force by less than 2%, so Eq. S25 remains a good approximation across all these different variations.

###### Summary

For the thin films at 25 and 100 nM, almost every row predicts 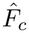 within the 95% confidence intervals of the measured values, all close to 1. At 300 and 650 nM, where the reinforcement is substantial, the measured 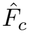 exceeds the slipping prediction in every row, even at the lower ends of its 95% confidence intervals, and in many rows lies close to the bonded prediction. The coating modulus is the largest source of uncertainty, followed by the coating thickness; the wall parameters change the prediction by ≲10%. For every choice we test, the measured reinforcement at 300 and 650 nM is therefore larger than a freely slipping coating would give, whereas how close it lies to the bonded prediction depends mainly on the coating modulus and the coating thickness.

##### S2.14. Assumptions and Limitations

Our model is deliberately minimal. It aims to capture the mechanism, a thicker coating raising the bending stiffness of the wall and making the shell harder to buckle, rather than to predict the buckling force precisely. It rests on several simplifications, some of which the thickest coatings push to or beyond their limits. (i) The buckling force under a local load is estimated from buckling under uniform pressure (Eq. S11). This extension is heuristic, which is why we compare only normalized buckling forces, 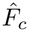. The unknown prefactor cancels in 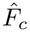 only if the coating changes the stiffnesses of the wall without changing the way in which the shell buckles. At the molecular scale, buckling may involve the disruption of lattice bonds, as coarse-grained simulations of microtubule nanoindentation suggest [80]. Our model does not resolve these events. Following previous work [26, 27], we treat the wall as a continuous elastic shell and assume that the onset of buckling is set by the stiffness of the wall rather than by the strength or dynamics of individual bonds. Consistent with this, we predict the bare buckling force within a factor of ∼1.5 from the measured stiffness alone, and estimate the increase in buckling force with coating thickness (Fig. 4e). (ii) The microtubule wall is treated as a thin, homogeneous, isotropic shell, although *t/R* ≈ 0.2 and the wall is strongly anisotropic, with much weaker bonds between protofilaments than along them [81]. Because *t/R* is not very small, the dent is only about twice as long as the radius 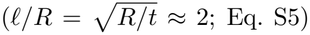, so the terms neglected in the scaling estimates are smaller only by (*R/ℓ*)^2^ ≈ 0.2. Calibrating *E*_MT_ on the same geometry, as in previous studies [26, 27], absorbs part of this error. (iii) The coated wall is treated as a flat plate, which requires the coating to be thin compared with the radius of the wall, *n* ≲ *R/t* ≈ 4.5. The mean coating at 650 nM is at this limit (*h* ≈ *R*), and thicker local patches, as well as the *h* + 3 nm row of the Sensitivity Analysis, lie beyond it. For such thick coatings, the curvature of the coated wall, which the flat-plate treatment ignores, could lower the bonded prediction. (iv) The Kirchhoff–Love assumption neglects shear through the thickness. A soft coating bonded on one side can follow the bending strain of the wall (Eq. S12) only through shear across its thickness, so the bonded limit likely overestimates the reinforcement for thick coatings [70]. (v) The coating is treated as uniform, with the mean thickness, whereas its local thickness varies widely along and between microtubules: at 300 and 650 nM, the standard deviation of the measured height (13–15 nm) exceeds the mean coating thickness (6–11 nm; Fig. S5 and Table S2), and the indentation sites were not matched to the local thickness. Because 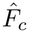 grows faster than linearly with *h*, thicker patches would raise the average reinforcement above the prediction at the mean thickness. The measured heights are also lower bounds, because the coating is compressed when heights are read (Reference Parameters), which would raise the predictions further. (vi) The coating is treated as elastic, justified by the short loading times compared with its relaxation time, with a single modulus measured at 650 nM and assumed to be the same at all concentrations. Condensates can also be internally heterogeneous at the nanoscale, with local differences in molecular mobility and aging [79]. The modulus is also an effective value: the Hertz fit treats the coating as a half-space, although the contact radius is comparable to the coating thickness, and it neglects adhesion between the tip and the coating, although retraction curves show pull-off forces of under ∼50 pN, comparable to the forces in the fit window. Corrections for the finite thickness of the coating and for the compliance of the shell bracket the reference value from opposite sides (Sensitivity Analysis). (vii) The model treats the tip load as a point force on the wall and ignores the effective contact area over which the load acts. On a bare microtubule, the stiff wall keeps this area small, so the load acts nearly at a point. On a coated microtubule, the tip sinks into the soft coating: the contact radius is already ∼8–11 nm at the forces of the Hertz fit (Reference Parameters) and grows further toward the buckling force, so the coating transmits the load to the wall over a larger patch. The effective contact area is ultimately limited by the size of the tip itself (nominal radius 20 nm), which is comparable to the dent length. A load spread over a larger area, at lower pressure, needs a larger total force to buckle the shell. Because the effective contact area is difficult to determine precisely, we keep the point-force description, and note this as one of the effects that could make the measured reinforcement exceed the prediction. Indenting the coating also adds to the measured indentation, which is why coated microtubules appear more compliant (Fig. 3f) even though they buckle at higher forces. (viii) Microtubules rest on a surface, whereas the model treats a free shell with a coating that is uniform around the circumference.

These simplifications act in opposite directions. Variations in the local coating thickness, compression of the coating during imaging and the larger effective contact area under the tip would make the measured reinforcement exceed the prediction. Shear across a thick, soft bonded coating and the curvature of thick coatings would instead make the bonded prediction too high. The effective coating modulus could push the prediction in either direction. Because we cannot determine the net effect, we compare the model with the data only at the level of the magnitude of the reinforcement and its trend with coating thickness.

